# Temporal patterns of heroin self-administration reveal individual differences in motivation and heroin seeking in heterogeneous stock rats

**DOI:** 10.64898/2026.12.09.772725

**Authors:** Mary A. Bishara, Layaly Nono, Massimo Koffler, Tate Griffin, Paola Campo, XiuYing Geng, Alessandra Matzeu, Junjie Lin, Hillary Chen, Chanel Corpuz, Joshua Cervantes, Wendy Lou, Belem Osorio, Sarai Wilson, Brianna Zhang, Madison O’Connell, Marsida Kallupi, Abraham Palmer, Giordano de Guglielmo

## Abstract

Individual vulnerability to opioid use disorder (OUD) varies considerably, yet little is known about how the temporal organization of drug consumption relates to addiction-related behaviors. We characterized heroin-taking duration and the proportion of infusions occurring in rapid bouts in 193 male and female heterogeneous stock rats given extended access to heroin (15 sessions, 12 h/day). Despite identical access conditions, three behavioral profiles emerged: short-duration (20.7%), low-bout (57.0%), and high-bout (22.3%). Although heroin-taking duration was similar in low-bout and high-bout rats, high-bout rats consumed approximately twice as much heroin. Rapid infusion bouts emerged early, remained stable across sessions, and occurred more frequently than expected based on individual rates of heroin intake. Notably, escalation of heroin intake occurred predominantly outside rapid bouts. High-bout rats exhibited greater motivation for heroin under a progressive-ratio schedule, without a corresponding increase in cue-induced heroin seeking. Heroin-taking duration and bout percentage accounted for an additional 11.7 percentage points of explained variance in cue-induced reinstatement beyond total heroin intake, sex, and cohort. Cross-validation showed that these measures improved the prediction of cue-induced heroin seeking when each cohort was analyzed using models fitted to the other four cohorts. Longer heroin-taking duration was associated with greater cue-induced heroin seeking after accounting for total intake and bout percentage. These findings demonstrate that the temporal organization of heroin self-administration captures individual differences in addiction-related behaviors beyond total heroin intake and may provide additional behavioral phenotypes for investigating the genetic and neurobiological determinants of opioid addiction vulnerability.

## Introduction

Individual vulnerability to opioid use disorder varies considerably, even among individuals with similar histories of drug exposure [1]. This heterogeneity is also observed in rats given extended access to opioids, which exhibit substantial individual differences in the escalation of drug intake and the development of addiction-like behaviors [2–5]. Recent large-scale studies in genetically diverse heterogeneous stock (HS) rats have characterized individual differences in cocaine, oxycodone, and heroin self-administration [6–8] and identified genetic loci associated with vulnerability to heroin addiction [9]. However, relatively little attention has been paid to how individual animals distribute their drug intake within self-administration sessions.

The temporal pattern of drug intake can influence brain drug concentrations and the development of addiction-like behaviors independently of total consumption [10]. Intermittent access to cocaine produces repeated peaks in brain cocaine concentrations and promotes motivation and drug seeking despite lower consumption than extended-access procedures [11,12]. Similarly, intermittent access to heroin produces burst-like consumption, higher estimated peak brain concentrations of heroin and its metabolites, and greater cue-induced heroin seeking during early abstinence [13]. Intermittent access to fentanyl also promotes addiction-like behaviors [14], whereas intermittent and continuous access to heroin produced comparable motivation in HS rats despite differences in consumption [15]. Together, these findings suggest that total drug intake alone may not adequately characterize vulnerability to addiction.

Although these studies manipulated drug availability, less is known about temporal patterns of drug consumption that emerge spontaneously under identical access conditions. Individual differences in the temporal organization of cocaine self-administration during initial drug exposure predicted the subsequent development of addiction-like behaviors [16]. During extended access to heroin, inter-infusion intervals progressively decrease as intake escalates [4], and removing the timeout following each infusion promotes burst-like consumption [17]. Whether individual rats spontaneously develop distinct patterns of heroin consumption under identical access conditions and whether these patterns are associated with subsequent addiction-related behaviors remain unclear.

Using a previously established model of heroin addiction vulnerability in HS rats [8,9], we characterized individual differences in heroin-taking duration and the proportion of infusions occurring in rapid succession (rapid infusion bouts) in 193 male and female rats given extended access to heroin. We examined the emergence and stability of these temporal patterns, their associations with motivation for heroin, extinction responding, and heroin-primed and cue-induced reinstatement, and whether they provided information about addiction-related behaviors beyond total heroin intake.

## Materials and Methods

### Animals

Male and female heterogeneous stock (HS) rats (McwiWfsmAap:HS; RRID: RGD_155269102), a genetically diverse population derived from eight inbred founder strains [18,19], were obtained from the breeding colony at the University of California San Diego (UCSD). Rats were approximately 60 days old and weighed 150–300 g at the beginning of the experiment. Animals were pair-housed under a 12-h light/dark cycle with food and water available ad libitum. All procedures were approved by the UCSD Institutional Animal Care and Use Committee (Protocol S21145) and conducted in accordance with the National Institutes of Health Guide for the Care and Use of Laboratory Animals. Of the 197 rats tested across five cohorts, four died before completing 12 self-administration sessions and were excluded. The remaining 193 rats (93 females and 100 males) were included in analyses for which data were available. Sample sizes for individual behavioral assessments and reasons for incomplete records are provided in Supplementary Table S1. Missing data were not imputed.

### Heroin self-administration

Rats were implanted with intravenous catheters in the right jugular vein, as previously described [6,7,20]. Following one week of recovery, heroin self-administration was conducted in operant chambers (Med Associates, St. Albans, VT, USA) according to previously established procedures [6–9]. Rats underwent fifteen 12-h self-administration sessions (four sessions per week) under a fixed-ratio 1 schedule of reinforcement. Each active lever response resulted in a heroin (NIDA Drug Supply Program) infusion (20 µg/kg/100 µl) paired with a 5-s presentation of a tone and cue light, followed by a 20-s timeout. Inactive lever responses and responses during timeout had no programmed consequences. Sessions ended after 12 h or upon reaching 300 infusions. Additional surgical and experimental details are provided in the Supplementary Methods.

### Addiction-related behaviors

Following self-administration session 12, motivation for heroin was assessed under a progressive-ratio (PR) schedule of reinforcement [8,9,21]. The response requirement for the nth infusion was calculated as 5 × e^(0.2n) − 5, rounded to the nearest integer. The session ended after 12 h or 1 h without an infusion, and motivation was quantified as the number of infusions earned. Rats subsequently completed three additional fixed-ratio 1 sessions.

Following the last self-administration session, rats underwent a 6-h session without heroin delivery or cue presentation. After 4 h of extinction, rats received a priming injection of heroin (0.25 mg/kg, s.c.). Active lever responding during the 2 h preceding and following the injection was compared to assess heroin-primed reinstatement. Rats subsequently underwent six daily 2-h extinction sessions, followed by a 2-h cue-induced reinstatement test in which active lever responses resulted in cue presentation without heroin delivery [8,9]. Extinction responding was quantified as the mean number of active lever responses across the six sessions.

### Temporal patterns of heroin self-administration

Three measures were used to characterize heroin consumption: total heroin intake (mean infusions per session), heroin-taking duration, and the percentage of infusions occurring in rapid bouts (bout percentage). Heroin-taking duration was calculated by subtracting all intervals exceeding 30 min without a heroin infusion from the 12-h session, including intervals preceding the first and following the last infusion. A rapid infusion bout was defined as at least five consecutive infusions separated by inter-infusion intervals of 40 s or less. Bout percentage was calculated across the sessions analyzed.

Infusion timestamps beyond the first 100 infusions of each session were reconstructed from active lever responses according to the programmed timeout. Validation against recorded timestamps and sensitivity analyses are described in the Supplementary Methods and Supplementary Table S4.

Behavioral measures were calculated across sessions 10–12 for PR responding and sessions 10–15 for the remaining behavioral outcomes. For descriptive comparisons, rats were classified as short-duration (heroin-taking duration < 3 h), low-bout (duration ≥ 3 h and bout percentage ≤ 10%), or high-bout (duration ≥ 3 h and bout percentage > 10%). Regression analyses used the temporal measures as continuous variables.

### Statistical analysis

Heroin infusions and lever responding across self-administration sessions, extinction sessions, and reinstatement conditions were analyzed using linear mixed-effects models fitted to all available observations. Heroin infusion counts were square-root transformed, and lever response counts were log-transformed [log(x + 1)]. Fixed effects were assessed using type III F tests with Satterthwaite degrees of freedom, followed by comparisons of estimated marginal means with Holm’s correction for multiple comparisons. Behavioral comparisons were also performed using Wilcoxon signed-rank, Mann–Whitney U, Kruskal–Wallis, and chi-square tests, as appropriate. Associations between behavioral measures were assessed using Spearman’s rank correlation. Differences between behavioral profiles were quantified using Hedges’ g with bootstrap 95% confidence intervals (CIs). Model specifications, diagnostics, and sensitivity analyses are provided in the Supplementary Methods and Supplementary Table S2A.

Associations between heroin consumption and subsequent behavioral outcomes were examined using multiple linear regression of rank-based inverse normal scores calculated within sex. The baseline model included total heroin intake, sex, and cohort. Additional models included heroin-taking duration, bout percentage, or both temporal measures (joint model). Changes in explained variance (R²) between nested models were evaluated using F tests. Differences between standardized regression coefficients across behavioral outcomes were assessed using bootstrap comparisons and Wald tests. Holm’s correction was applied to account for multiple comparisons [22]. Robustness was assessed using alternative definitions of the temporal measures, nonlinear models of total heroin intake, negative binomial regression of untransformed counts, and models adjusting for baseline responding. Predictive performance was evaluated using leave-one-cohort-out cross-validation. Cohort-specific regression coefficients were combined using a DerSimonian–Laird random-effects model [23], with heterogeneity quantified using the I² statistic [24].

To determine whether rapid infusion bouts occurred more frequently than expected by chance, infusion timestamps were randomly distributed within 10-min intervals while preserving the observed number of infusions and the programmed timeout. Reliability was assessed using split-half correlations with Spearman–Brown correction.

Analyses were performed using Python, SciPy [25], statsmodels [26] and R, as detailed in the Supplementary Methods. All tests were two-sided, with statistical significance defined as p < 0.05 after correction for multiple comparisons where appropriate. Data are presented as mean ± SEM or effect sizes with 95% CIs. Detailed statistical procedures are provided in the Supplementary Methods.

### Data and code availability

The data that support the findings of this study and the analysis code are available from the corresponding author upon reasonable request.

## Results

### Behavioral characterization of heroin self-administration and reinstatement

Heroin intake increased across the 15 extended-access self-administration sessions (p < 0.0001; Fig. 1A, B). Comparison of sessions 1–3 and sessions 13–15 revealed greater escalation in females than in males (p = 0.008). Rats preferentially responded on the active lever throughout self-administration (Fig. 1C). Motivation for heroin varied considerably across animals, with a median of six infusions earned under the progressive-ratio (PR) schedule (range: 0–19; Fig. 1D). Females earned more infusions than males (p = 0.04). Active lever responding increased following a priming injection of heroin (Fig. 1E), decreased across the six subsequent extinction sessions, and increased upon presentation of heroin-associated cues (all p < 0.0001; Fig. 1F). Although the four behavioral outcomes were positively correlated (Spearman’s ρ = 0.45–0.65), they exhibited substantial individual variability and were examined separately in subsequent analyses.

**Fig. 1.**
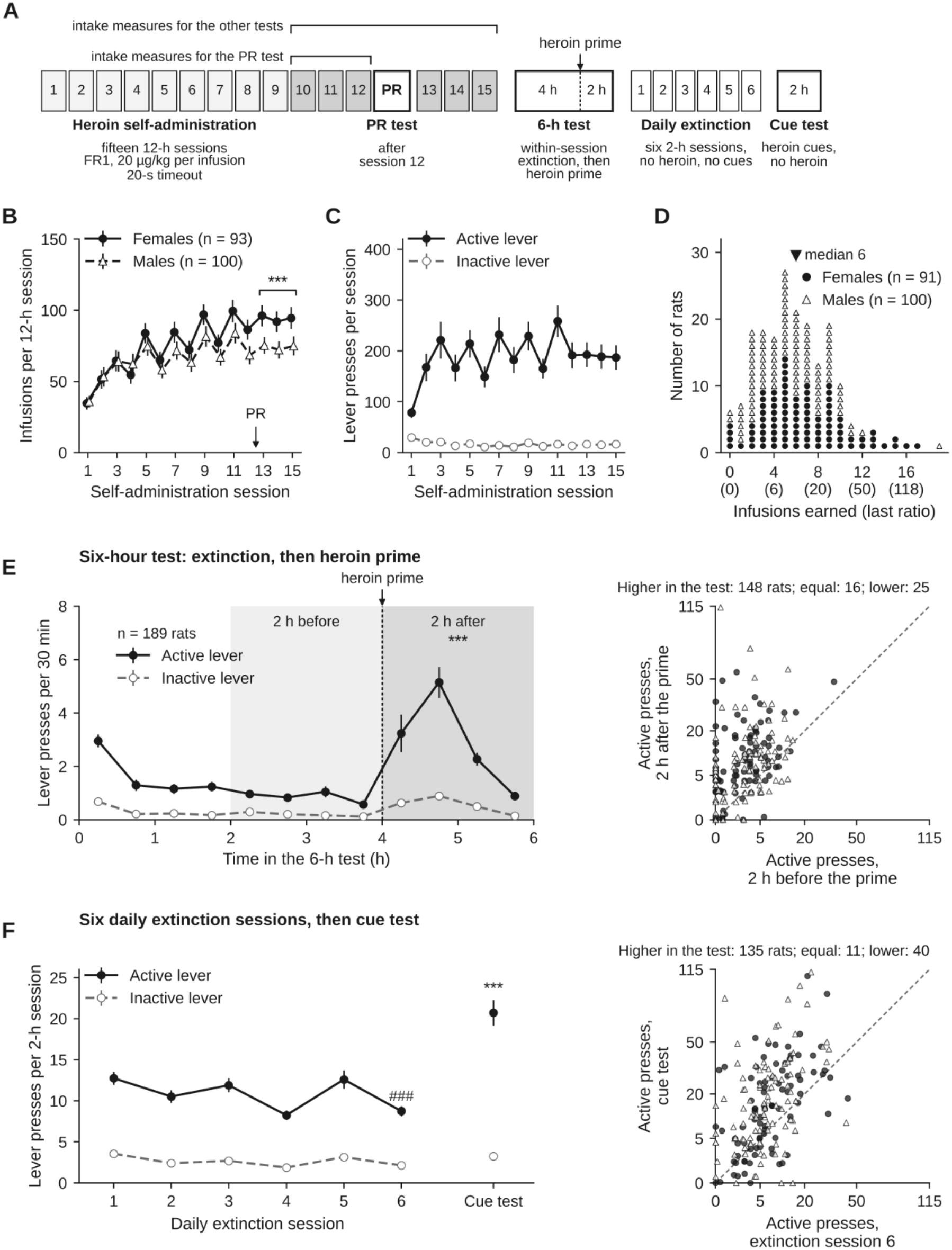
Escalation of heroin self-administration, motivation for heroin, extinction, and reinstatement of heroin seeking in HS rats. (**A**) Experimental timeline: fifteen 12-h heroin self-administration sessions (20 µg/kg per infusion, FR1 schedule, 20-s timeout) with a progressive-ratio (PR) test after session 12; after session 15, a heroin-primed reinstatement test (4 h of extinction, a heroin prime, and 2 h of additional testing), six daily 2-h extinction sessions, and a 2-h cue-induced reinstatement test. Brackets indicate the sessions used to calculate heroin intake and temporal measures for PR responding (sessions 10–12) and the remaining outcomes (sessions 10–15). (**B**) Heroin infusions per session in females (n = 93) and males (n = 100); arrow, PR test. Session: F(14, 1714.7) = 26.34, p < 0.0001; sex: F(1, 191.0) = 1.38, p = 0.242; sex × session: F(14, 1714.7) = 1.11, p = 0.346. Intake increased from sessions 1–3 to sessions 13–15 (t(209.6) = 8.80), in females (t(209.9) = 7.98) and in males (t(209.4) = 4.40; all p < 0.0001), and more in females (male–female contrast: t(209.6) = −2.69, p = 0.008). ***p < 0.0001, sessions 13–15 vs. sessions 1–3 across both sexes. (**C**) Active and inactive lever responses across self-administration sessions (n = 193). Lever: F(1, 192.5) = 695.48; session: F(14, 2173.8) = 13.63; lever × session: F(14, 2039.8) = 19.83 (all p < 0.0001). Active exceeded inactive lever responding in all 15 sessions (all p < 0.0001). (**D**) Infusions earned under the PR schedule, with the corresponding final ratio completed in parentheses (n = 191). Females earned more infusions than males (6.6 ± 0.4 vs. 5.5 ± 0.3; Mann–Whitney U = 5328, p = 0.041; n = 91 females and 100 males). Each symbol represents one rat. (**E**) Heroin-primed reinstatement (n = 189). Left: active and inactive lever responses in successive 30-min intervals; dotted line, heroin prime; shaded areas, the 2-h periods preceding and following the prime. Lever: F(1, 188.0) = 359.48; condition: F(1, 188.0) = 146.77; lever × condition: F(1, 188.0) = 36.50 (all p < 0.0001). Responding increased after the prime on the active (t(351.3) = 13.30) and inactive levers (t(351.3) = 5.97; both p < 0.0001). Right: individual active lever responses before and after the prime. ***p < 0.0001, post-prime vs. pre-prime responding. (**F**) Extinction and cue-induced reinstatement. Left: active and inactive lever responses across the six extinction sessions and during cue-induced reinstatement. Extinction (n = 189): lever, F(1, 186.1) = 645.90, p < 0.0001; session, F(5, 848.6) = 13.29, p < 0.0001; lever × session, F(5, 701.9) = 1.73, p = 0.126. Responding decreased from extinction session 1 to session 6 on the active (t(763.0) = −5.49, p < 0.0001) and inactive levers (t(764.5) = −3.15, p = 0.010). Cue-induced reinstatement: lever, F(1, 187.1) = 559.06; condition, F(1, 184.3) = 49.21; lever × condition, F(1, 186.2) = 27.47 (all p < 0.0001). Heroin-associated cues increased responding on the active (t(313.3) = 8.73, p < 0.0001) and inactive levers (t(313.3) = 3.10, p = 0.002). Right: individual active lever responses during the last extinction session and cue-induced reinstatement (n = 186). ###p < 0.0001, extinction session 6 vs. session 1; ***p < 0.0001, cue-induced reinstatement vs. extinction session 6. Right panels of E and F: dashed lines, line of equality; square-root axes; numbers of rats with increased, unchanged, or decreased responding above each panel. Data are mean ± SEM of untransformed counts where applicable. Analyses used linear mixed-effects models of transformed counts with Satterthwaite degrees of freedom and Holm-corrected post hoc comparisons, except the Mann–Whitney U test in D. Filled circles, females; open triangles, males. Complete statistical results are provided in Supplementary Table S2.

### Individual differences in temporal patterns of heroin self-administration

Despite identical access conditions, rats exhibited marked individual differences in the temporal organization of heroin consumption (Fig. 2A, B). During sessions 10–15, heroin-taking duration averaged 6.5 h per session, and rapid infusion bouts were absent in 122 of 193 rats. Among the remaining animals, the proportion of infusions occurring in rapid bouts ranged up to 84% (Supplementary Fig. S1).

**Fig. 2.**
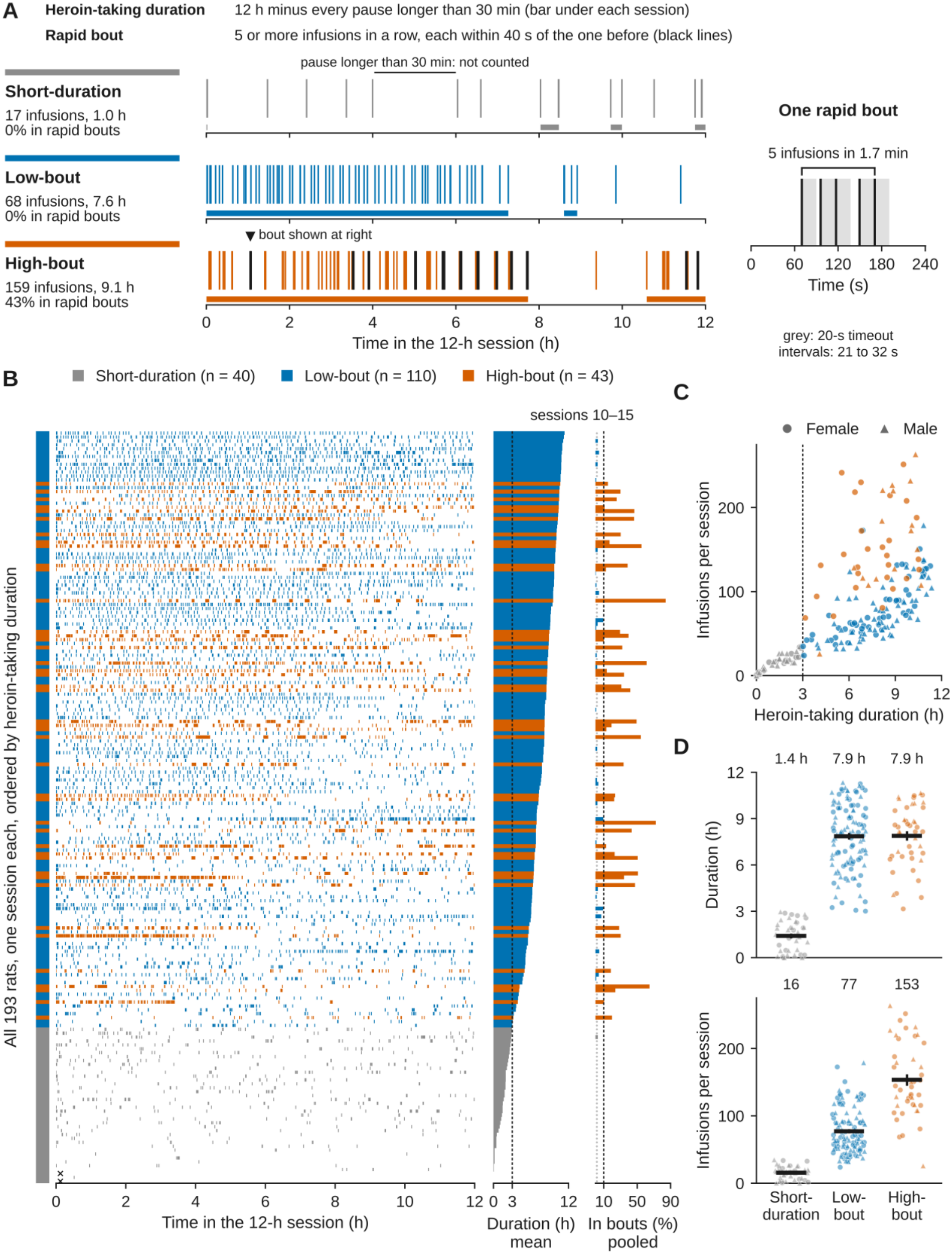
Individual differences in temporal patterns of heroin self-administration under identical access conditions. (**A**) Representative self-administration sessions for the three behavioral profiles. Vertical lines, heroin infusions; horizontal bars below the infusion timestamps, periods included in heroin-taking duration (intervals exceeding 30 min without an infusion excluded); black lines in the bottom panel, infusions within rapid bouts (defined as at least five consecutive infusions with inter-infusion intervals of 40 s or less). Right: expanded view of a representative rapid infusion bout; grey shading, 20-s timeout periods. (**B**) Representative sessions for all 193 rats, ordered by heroin-taking duration (for each rat, the session most representative of its mean intake measures across sessions 10–15). Vertical marks, infusions; crosses, sessions without infusions; colors, behavioral profiles. Bars on the right show mean heroin-taking duration and bout percentage across sessions 10–15; dashed lines, thresholds defining the profiles (3 h and 10%, respectively). (**C**) Relationship between total heroin intake and heroin-taking duration (Spearman’s ρ = 0.772, n = 193, p < 0.0001). (**D**) Heroin-taking duration and total heroin intake in short-duration (grey; duration < 3 h; n = 40), low-bout (blue; duration ≥ 3 h and bout percentage ≤ 10%; n = 110), and high-bout rats (orange; duration ≥ 3 h and bout percentage > 10%; n = 43). Total heroin intake differed across profiles (Kruskal–Wallis test, H(2) = 127.23, p < 0.0001) and was greater in high-bout than in low-bout (U = 4182) and short-duration rats (U = 1712.5), and in low-bout than in short-duration rats (U = 4381; all p < 0.0001). Despite comparable heroin-taking duration (U = 2390, p = 0.921; Hedges’ g = 0.01, 95% CI [−0.33, 0.35]), high-bout rats consumed approximately twice as much heroin as low-bout rats (Hedges’ g = 1.87, 95% CI [1.43, 2.41]). Pairwise comparisons used two-sided Mann–Whitney U tests with Holm’s correction. Black bars, mean ± SEM, with group means above the individual data points. In C and D, each symbol represents one rat (circles, females; triangles, males). Distributions of inter-infusion intervals, heroin-taking duration, and bout percentage are shown in Supplementary Fig. S1.

Based on the two temporal measures, rats were classified into three behavioral profiles: short-duration (n = 40, 20.7%), low-bout (n = 110, 57.0%), and high-bout (n = 43, 22.3%; Fig. 2B–D). Short-duration rats consumed relatively little heroin (15.8 infusions per session). Despite nearly identical heroin-taking durations (7.9 h), high-bout rats consumed approximately twice as much heroin as low-bout rats (153 vs. 77 infusions per session). Although rapid bouts accounted for much of this difference, heroin consumption outside bouts was also greater in high-bout rats.

Total heroin intake was positively correlated with heroin-taking duration (ρ = 0.77) and bout percentage (ρ = 0.68), whereas the correlation between the two temporal measures was weaker (ρ = 0.27). Females consumed more heroin than males, but no significant sex differences were detected in either temporal measure.

### Rapid infusion bouts emerge early and remain stable across self-administration sessions

During sessions 10–15, 1,933 rapid infusion bouts were identified in 71 rats, most of which occurred in high-bout rats. Bouts comprised a median of six infusions, with a median inter-infusion interval of 22.9 s. Bout percentage exhibited high split-half reliability (0.91; Fig. 3A, B).

**Fig. 3.**
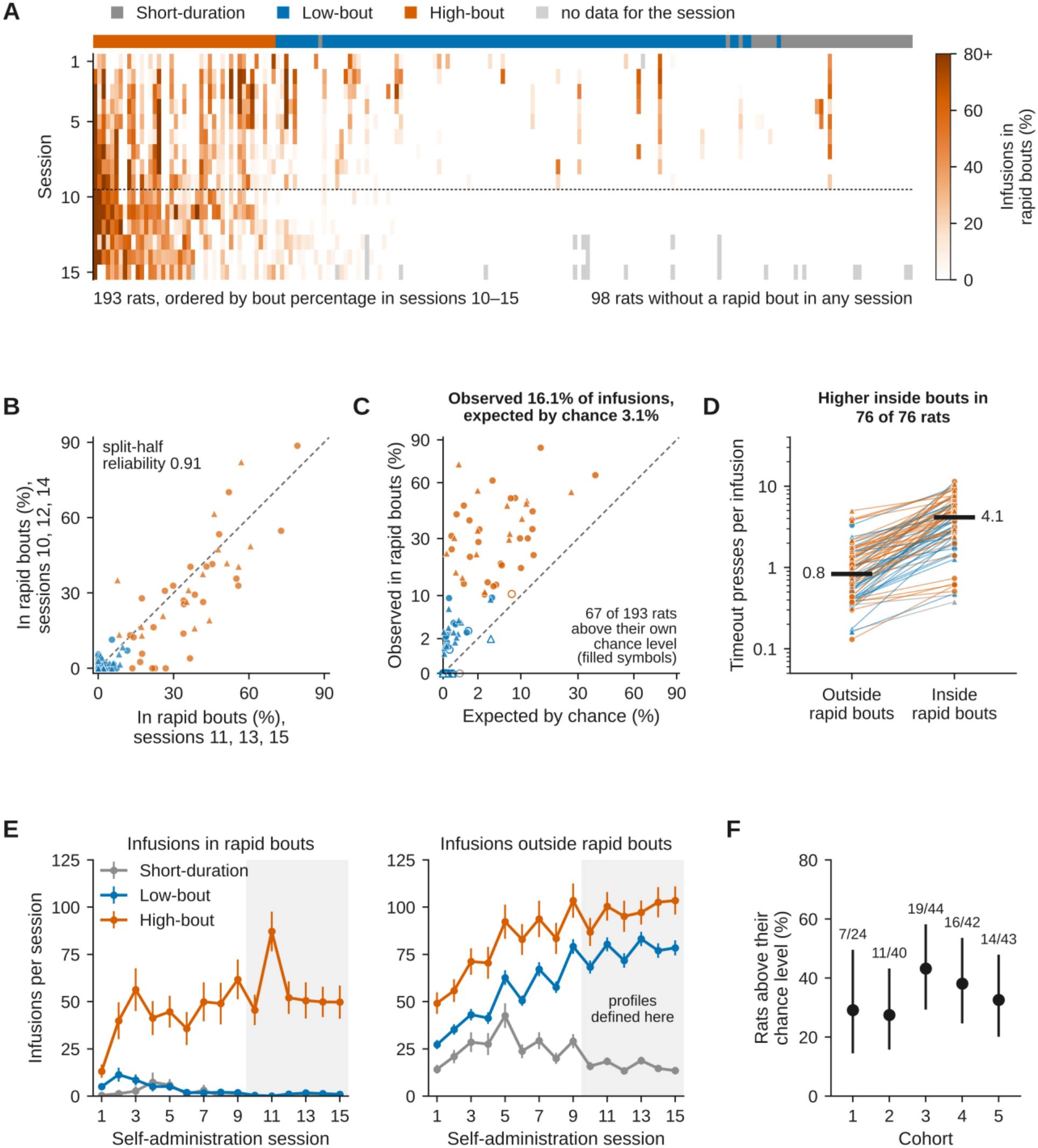
Rapid infusion bouts emerge early, remain stable across sessions, and contribute minimally to the escalation of heroin intake. **(A)** Percentage of infusions occurring in rapid bouts for each rat (columns) and self-administration session (rows). Rats are ordered by decreasing bout percentage during sessions 10–15; the bar above the heatmap shows the behavioral profiles. Light grey cells, missing sessions; dotted line, beginning of the period used to define the profiles. Bout percentage during sessions 1–3 was positively correlated with bout percentage during sessions 10–15 (Spearman’s ρ = 0.484, n = 193, p < 0.0001). Of the 43 high-bout rats, 20 exhibited at least one rapid infusion bout during the first session and 27 by session 3. (B) Bout percentage during even-numbered (10, 12, and 14) versus odd-numbered (11, 13, and 15) sessions (Spearman’s ρ = 0.837, n = 193, p < 0.0001; Spearman–Brown-corrected split-half reliability, 0.91, 95% CI [0.86, 0.95], 2,000 bootstrap resamples). (**C**) Observed versus expected bout percentage during sessions 10–15 (square-root axes). Expected values were obtained from 1,000 simulations in which infusion timestamps were randomly distributed within 10-min intervals, preserving the number of infusions within each interval and the 20-s timeout. Across all rats, rapid bouts accounted for 16.1% of infusions compared with 3.1% in the simulated data, and observed bout percentages were higher than expected (Wilcoxon signed-rank test, W = 1549, n = 193, p < 0.0001). Filled symbols, rats whose observed bout percentage exceeded the 95th percentile of their simulated distribution (67 of 193 rats, including 42 of 43 high-bout rats). (**D**) Active lever responses per infusion during the 20-s timeout (no programmed consequences), outside and within rapid bouts, in rats with at least 20 infusions in rapid bouts across the 15 self-administration sessions (n = 76). Timeout responding was greater within than outside rapid bouts in all 76 rats (median: 4.14 vs. 0.83 responses per infusion; Wilcoxon signed-rank test, W = 0, p < 0.0001). Lines connect paired observations; black bars, medians; logarithmic vertical axis. (**E**) Infusions per session within (left) and outside (right) rapid bouts in the three behavioral profiles (mean ± SEM; shaded area, sessions used to define the profiles). From sessions 1–3 to sessions 13–15, heroin intake outside rapid bouts increased in low-bout (n = 107, W = 173.5, p < 0.0001) and high-bout rats (n = 43, W = 133, p < 0.0001), but not in short-duration rats (n = 40, W = 265.5, p = 0.052); intake within rapid bouts decreased in low-bout rats (W = 200, p = 0.013) and did not change significantly in high-bout (W = 286, p = 0.147) or short-duration rats (W = 2, p = 0.593; two-sided Wilcoxon signed-rank tests). (**F**) Percentage of rats in each cohort whose observed bout percentage exceeded the 95th percentile of their simulated distribution, with Wilson 95% confidence intervals and animal numbers above each data point. Dashed lines in B and C, line of equality. In B–D, each symbol represents one rat (circles, females; triangles, males). Colors indicate behavioral profiles as defined in Fig. 2. All reported p values are uncorrected for multiple comparisons.

Rapid bouts occurred substantially more frequently than expected based on individual rates of heroin intake (16.1% vs. 3.1% of infusions in observed and simulated sessions, respectively; Fig. 3C). Observed bout percentages exceeded the 95th percentile of the simulated distribution in 67 rats, including 42 of the 43 high-bout rats. Rapid bouts were also characterized by increased active lever responding during timeout periods (Fig. 3D).

Of the 43 high-bout rats, 20 exhibited rapid bouts during the first self-administration session and 27 within the first three sessions. Interestingly, escalation of heroin intake occurred predominantly outside rapid bouts. Across the entire population, infusions outside bouts increased from 37.5 to 68.5 per session between sessions 1–3 and 10–15, whereas infusions within bouts remained relatively unchanged (13.1 vs. 12.9; Fig. 3E). Rats exhibiting rapid bouts more frequently than expected by chance were identified in all five cohorts (Fig. 3F).

### Greater heroin intake and motivation in high-bout rats are not accompanied by greater cue-induced heroin seeking

Short-duration rats exhibited relatively low responding across behavioral tests and did not exhibit significant cue-induced reinstatement (p = 0.346). Compared with low-bout rats, high-bout rats exhibited greater PR responding and numerically greater responding during heroin-primed reinstatement and extinction (Fig. 4A–C). However, the latter differences did not reach statistical significance after correction for multiple comparisons. Despite consuming approximately twice as much heroin, high-bout and low-bout rats exhibited similar levels of responding during cue-induced reinstatement (25.7 vs. 24.8 responses; Fig. 4D). The standardized difference between high-bout and low-bout rats was greater for PR responding (Hedges’ g = 1.00) than for cue-induced reinstatement (g = 0.04; difference in g = −0.89 in the rats with all four outcomes, 95% CI [−1.43, −0.38], p = 0.0008; Fig. 4E). This finding was reproduced when behavioral profiles were defined using sessions 10–12 for both outcomes. No significant difference was detected between the standardized effect sizes for heroin-primed and cue-induced reinstatement.

**Fig. 4.**
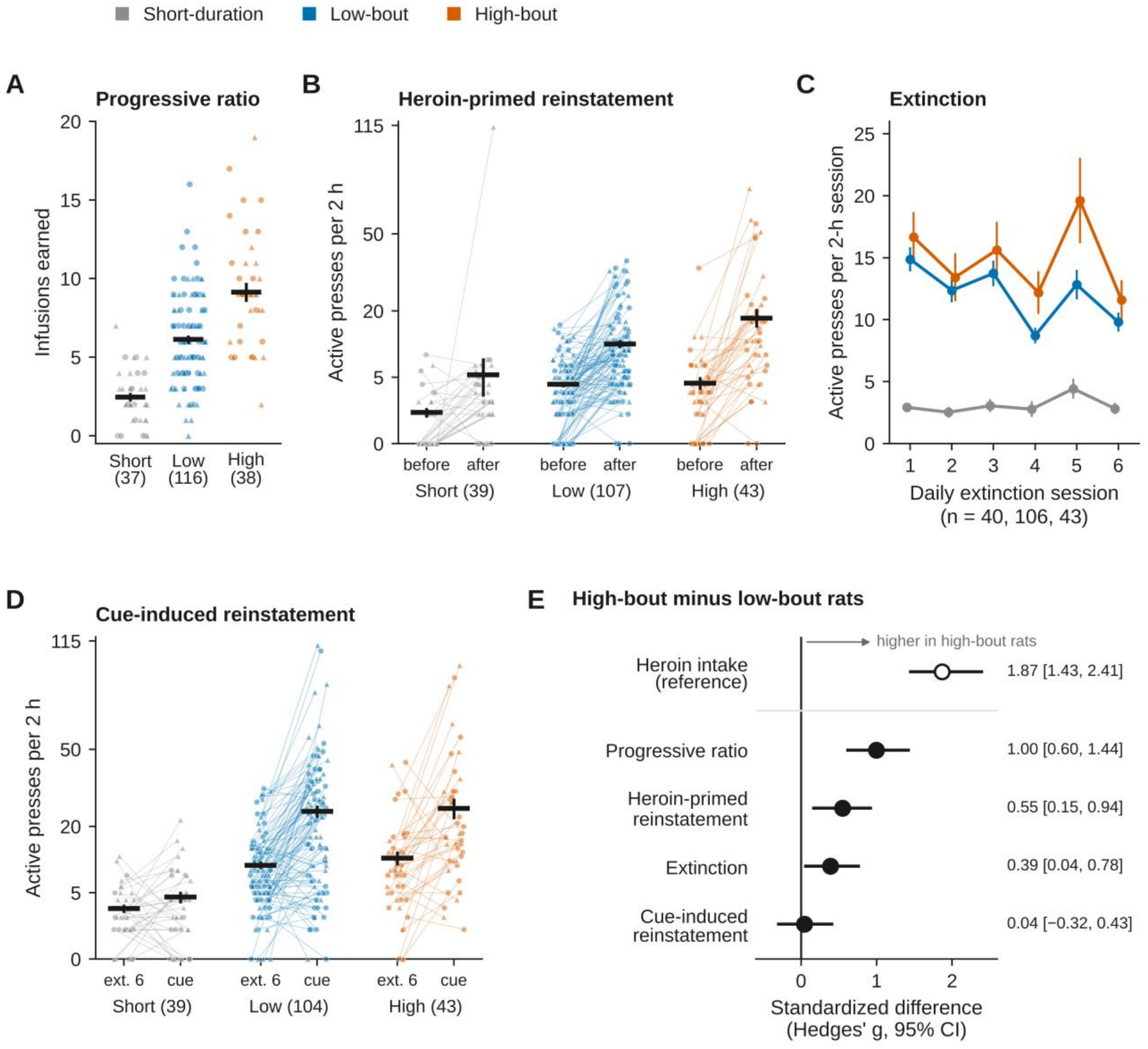
Greater heroin intake and motivation for heroin in high-bout rats are not accompanied by a corresponding increase in cue-induced heroin seeking. **(A)** Infusions earned under the progressive-ratio (PR) schedule, with behavioral profiles defined from sessions 10–12, preceding the PR test (short-duration, n = 37; low-bout, n = 116; high-bout, n = 38). PR responding differed across profiles (Kruskal–Wallis test, H(2) = 72.71, p < 0.0001): high-bout rats earned more infusions than low-bout (U = 3260.5) and short-duration rats (U = 1360), and low-bout more than short-duration rats (U = 3766.5; all p < 0.0001; Mann–Whitney U tests with Holm’s correction). (B) Active lever responses during the 2-h periods preceding and following the heroin prime (n = 190). Profile: F(2, 187.0) = 36.26, p < 0.0001; condition: F(1, 186.8) = 137.27, p < 0.0001; profile × condition: F(2, 186.7) = 4.33, p = 0.0145. Heroin-primed reinstatement was observed in short-duration (t(188.0) = 4.00), low-bout (t(185.8) = 9.37), and high-bout rats (t(185.8) = 8.39; all p < 0.0001). After the prime, responding was greater in low-bout (t(342.9) = 7.18) and high-bout rats (t(342.9) = 7.76) than in short-duration rats (both p < 0.0001); the difference between high-bout and low-bout rats did not reach significance after correction for multiple comparisons (t(342.9) = 2.07, p = 0.079). (C) Active lever responses across the six daily extinction sessions (n = 189). Profile: F(2, 185.9) = 77.32, p < 0.0001; session: F(5, 929.0) = 7.16, p < 0.0001; profile × session: F(10, 929.0) = 1.09, p = 0.368. Across sessions, responding was greater in low-bout (t(185.9) = 11.50) and high-bout rats (t(185.9) = 10.79) than in short-duration rats (both p < 0.0001), with no significant difference between high-bout and low-bout rats (t(185.9) = 1.31, p = 0.191). (**D**) Active lever responses during the last extinction session and cue-induced reinstatement (n = 189 in the mixed-effects model; n = 186 with paired observations). Profile: F(2, 181.1) = 52.11, p < 0.0001; condition: F(1, 180.2) = 41.33, p < 0.0001; profile × condition: F(2, 180.2) = 4.64, p = 0.0108. Cue-induced reinstatement was observed in low-bout (t(180.6) = 7.08, p < 0.0001) and high-bout rats (t(179.0) = 4.64, p < 0.0001), but not in short-duration rats (t(181.2) = 0.95, p = 0.346). During cue-induced reinstatement, responding was greater in low-bout (t(341.9) = 9.36) and high-bout rats (t(340.9) = 8.44) than in short-duration rats (both p < 0.0001), with no significant difference between high-bout and low-bout rats (t(340.1) = 0.61, p = 1.000). (**E**) Standardized mean differences between high-bout and low-bout rats (Hedges’ g with bootstrap 95% confidence intervals; 5,000 resamples) for total heroin intake (open symbol) and the four behavioral outcomes (filled symbols); positive values indicate greater intake or responding in high-bout rats. Total heroin intake, 1.87 [1.43, 2.41]; PR responding, 1.00 [0.60, 1.44]; heroin-primed reinstatement, 0.55 [0.15, 0.94]; extinction responding, 0.39 [0.04, 0.78]; cue-induced reinstatement, 0.04 [−0.32, 0.43]. The standardized difference was significantly greater for PR responding than for cue-induced reinstatement (cue minus PR: difference in Hedges’ g = −0.89, 95% CI [−1.43, −0.38], p = 0.0008; 43 high-bout and 103 low-bout rats with data for all four outcomes, profiles defined from sessions 10–15 for both outcomes), with comparable results when profiles were defined from sessions 10–12 for both outcomes (difference in Hedges’ g = −0.89, 95% CI [−1.42, −0.36], p = 0.002). Bootstrap p values are uncorrected. In **A**, **B**, and **D**, each symbol represents one rat, thin lines in B and D connect paired observations, and black bars show mean ± SEM; axes in B and D are on a square-root scale. Data are untransformed counts. Sample sizes are indicated below each panel and vary with the data available for each assessment. Circles, females; triangles, males; colors indicate behavioral profiles as defined in Fig. 2. Analyses in B–D used linear mixed-effects models of log-transformed counts [log(x + 1)] with Satterthwaite degrees of freedom and Holm-corrected post hoc comparisons. Complete statistical analyses are provided in Supplementary Table S2.

### Temporal patterns of heroin self-administration explain additional variability in addiction-related behaviors beyond total heroin intake

The inclusion of heroin-taking duration and bout percentage significantly increased the variance explained beyond total heroin intake, sex, and cohort for PR responding (3.6 percentage points), extinction responding (6.8 percentage points), and cue-induced reinstatement (11.7 percentage points), but not heroin-primed reinstatement (Fig. 5A).

**Fig. 5.**
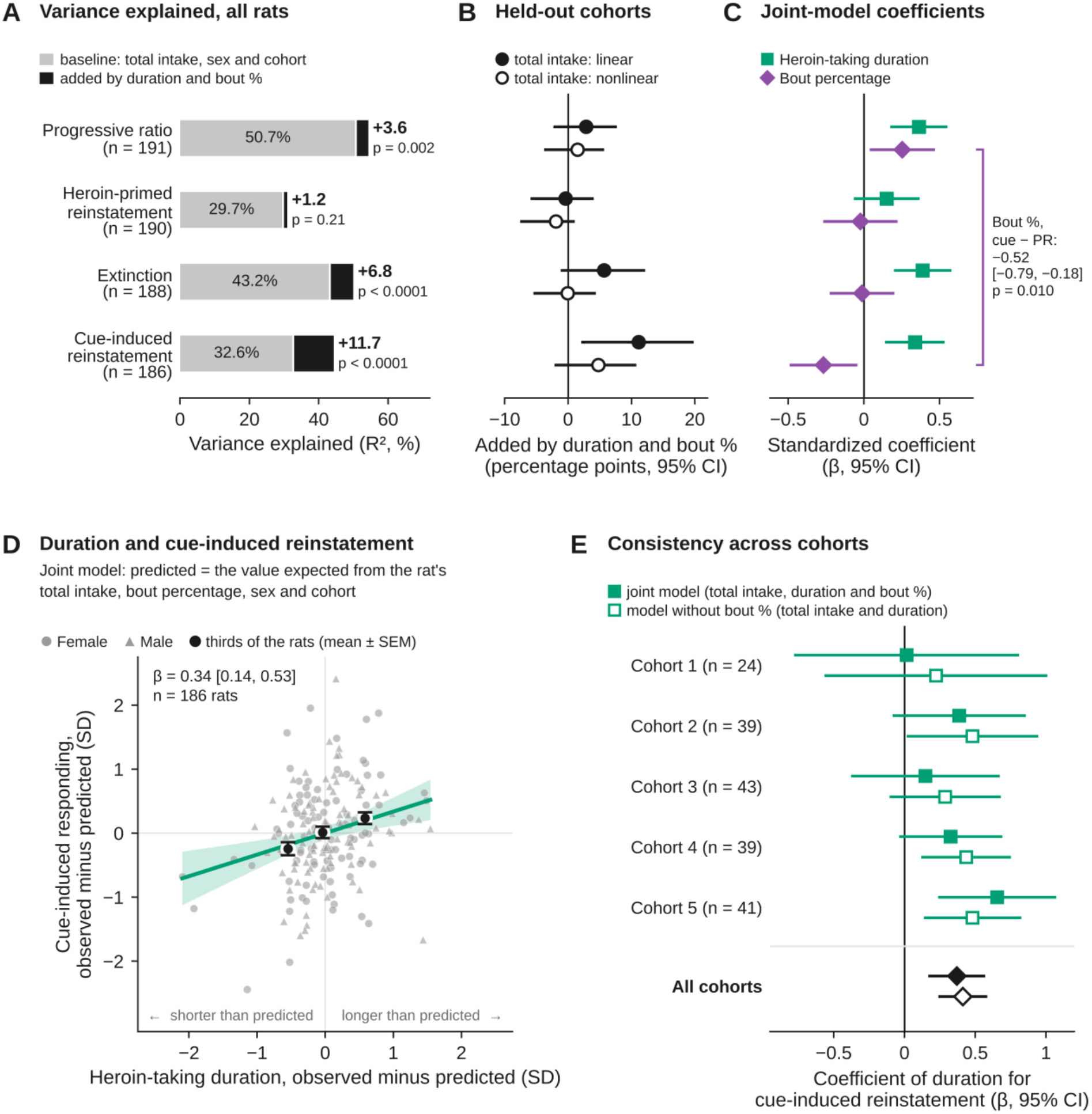
Temporal patterns of heroin self-administration explain additional variability in addiction-related behaviors beyond total heroin intake. **(A)** Variance explained by the baseline model (total heroin intake, sex, and cohort; grey) and additional variance explained by heroin-taking duration and bout percentage (black): 3.6 percentage points for progressive-ratio (PR) responding (F(2, 182) = 7.18, p = 0.002; n = 191), 1.2 for heroin-primed reinstatement (F(2, 181) = 1.60, p = 0.206; n = 190), 6.8 for extinction responding (F(2, 179) = 12.16, p < 0.0001; n = 188), and 11.7 for cue-induced reinstatement (F(2, 177) = 18.54, p < 0.0001; n = 186). F tests compared nested regression models; p values are Holm-corrected across the four behavioral outcomes. (B) Additional variance explained by the temporal measures when each cohort was evaluated using models fitted to the other four cohorts (leave-one-cohort-out cross-validation), with bootstrap 95% confidence intervals (CIs; 2,000 resamples). Filled and open circles, total heroin intake modeled linearly and nonlinearly (natural cubic spline), respectively. For cue-induced reinstatement, the temporal measures added 11.1 percentage points of explained variance when total heroin intake was modeled linearly (95% CI [2.0, 19.8], p = 0.017); the improvement was smaller and not significant when it was modeled nonlinearly (4.8 percentage points, 95% CI [−2.2, 10.7], p = 0.238). Bootstrap p values are uncorrected for multiple comparisons. (C) Standardized regression coefficients, with unadjusted 95% CIs, for heroin-taking duration (green squares) and bout percentage (purple diamonds) from the joint models, adjusted for total heroin intake, sex, cohort, and the other temporal measure. P values are Holm-corrected across the eight coefficients. Heroin-taking duration: PR responding, β = 0.36, t(182) = 3.79, p = 0.0015; heroin-primed reinstatement, β = 0.15, t(181) = 1.37, p = 0.520; extinction responding, β = 0.39, t(179) = 4.04, p = 0.0006; cue-induced reinstatement, β = 0.34, t(177) = 3.38, p = 0.0054. Bout percentage: PR responding, β = 0.25, t(182) = 2.31, p = 0.101; heroin-primed reinstatement, β = −0.02, t(181) = −0.19, p = 1.000; extinction responding, β = −0.01, t(179) = −0.12, p = 1.000; cue-induced reinstatement, β = −0.27, t(177) = −2.34, p = 0.101. Coefficients differed across outcomes for bout percentage (Wald χ²(3) = 14.03, p = 0.0029), but not for heroin-taking duration (Wald χ²(3) = 3.89, p = 0.273). The bracket indicates the significant difference between the bout percentage coefficients for cue-induced reinstatement and PR responding (difference = −0.52, bootstrap 95% CI [−0.79, −0.18], Holm-corrected p = 0.0096; n = 185 rats with all four behavioral outcomes; 5,000 bootstrap resamples). (**D**) Partial regression plot of the association between heroin-taking duration and cue-induced reinstatement after controlling for total heroin intake, bout percentage, sex, and cohort (n = 186); axes are residuals of rank-based standardized scores. Grey symbols, individual rats (circles, females; triangles, males); line and shaded area, fitted association and its 95% confidence band (joint-model coefficient: β = 0.34, 95% CI [0.14, 0.53], t(177) = 3.38, Holm-corrected p = 0.0054); black symbols, mean ± SEM for rats grouped into tertiles of residual heroin-taking duration (n = 62 per tertile). (**E**) Cohort-specific regression coefficients, with 95% CIs, for the association between heroin-taking duration and cue-induced reinstatement in models including (filled squares) and excluding (open squares) bout percentage; diamonds, pooled estimates from DerSimonian–Laird random-effects models. The pooled association was positive both including bout percentage (β = 0.37, 95% CI [0.17, 0.57], z = 3.60, p = 0.0003) and excluding it (β = 0.41, 95% CI [0.24, 0.58], z = 4.66, p < 0.0001), with no significant between-cohort heterogeneity (including bout percentage: Q(4) = 3.59, p = 0.464, I² = 0%; excluding bout percentage: Q(4) = 0.94, p = 0.919, I² = 0%). Statistical analyses are detailed in the Methods and Supplementary Tables S2 and S3.

Heroin-taking duration was positively associated with PR responding, extinction responding, and cue-induced reinstatement, with no significant differences between its regression coefficients across outcomes (Fig. 5C). In contrast, the association of bout percentage differed across behavioral outcomes (p = 0.003). Although the individual coefficients for PR responding and cue-induced reinstatement did not remain significant after correction for multiple comparisons, the difference between these coefficients was significant (β difference = −0.52, 95% CI [−0.79, −0.18], Holm-corrected p = 0.010).

After accounting for total heroin intake, bout percentage, sex, and cohort, longer heroin-taking duration was associated with greater cue-induced reinstatement (β = 0.34, 95% CI [0.14, 0.53]; Fig. 5D). This association was positive across all five cohorts (Fig. 5E).

Leave-one-cohort-out cross-validation revealed that the temporal measures improved prediction of cue-induced reinstatement by 11.1 percentage points of explained variance (95% CI [2.0, 19.8]; Fig. 5B). No significant predictive improvement was detected for the other behavioral outcomes. Modeling total intake nonlinearly reduced the improvement for cue-induced reinstatement to 4.8 percentage points (95% CI [−2.2, 10.7]).

The contribution of the temporal measures to cue-induced reinstatement was consistent across alternative definitions and statistical models (Supplementary Fig. S2; Supplementary Tables S3 and S4). These measures accounted for an additional 8.1 percentage points of explained variance after controlling for responding during the last extinction session (p < 0.0001), whereas no additional variance was explained in heroin-primed reinstatement after adjusting for baseline responding (Supplementary Fig. S4).

Exploratory analyses revealed no consistent sex differences in the associations between temporal measures and behavioral outcomes. Temporal measures obtained during the first five self-administration sessions explained less additional variance in cue-induced reinstatement than those obtained during sessions 10–15 and did not improve prediction beyond the latter measures.

## Discussion

The present study demonstrates that substantial individual variability in the temporal organization of heroin self-administration emerges in genetically diverse rats under identical drug access conditions. Approximately one-fifth of the rats exhibited a pattern of heroin consumption characterized by frequent rapid infusion bouts, which emerged during the initial stages of self-administration and remained relatively stable across sessions. Although rapid bouts accounted for a substantial proportion of the greater heroin consumption in these animals, escalation of heroin intake occurred predominantly outside bouts. Despite consuming approximately twice as much heroin and exhibiting greater motivation for heroin, high-bout rats did not show a corresponding increase in cue-induced heroin seeking compared with low-bout rats. Furthermore, the inclusion of heroin-taking duration and bout percentage improved the characterization of addiction-related behaviors beyond total heroin intake, with the greatest improvement observed for cue-induced reinstatement. These findings indicate that the temporal organization of heroin self-administration captures aspects of drug-taking behavior that are not adequately represented by conventional measures of heroin consumption and may provide additional behavioral phenotypes for investigating individual vulnerability to opioid addiction.

Individual differences in vulnerability to addiction have been extensively documented in animal models, particularly in studies assessing multiple addiction-like behaviors rather than drug consumption alone [27,28]. More recently, a large-scale behavioral characterization of heroin self-administration in HS rats identified vulnerable, intermediate, and resilient populations, with further analyses revealing distinct combinations of addiction-related behaviors among vulnerable animals [8]. Our findings extend these observations by demonstrating substantial individual variability in the temporal organization of heroin consumption itself. Approximately 21% of the rats exhibited short periods of heroin-taking behavior, consumed relatively little heroin, and showed low levels of responding across subsequent behavioral tests. Although these characteristics resemble those previously described in resilient animals, the contribution of their limited heroin exposure to this behavioral profile cannot be excluded. Among rats exhibiting sustained heroin self-administration, however, considerable differences in total heroin consumption were observed despite nearly identical heroin-taking durations. This observation is particularly relevant because the availability and nature of alternative rewards can profoundly influence heroin consumption and subsequent heroin seeking [29–31]. Collectively, these findings support a multidimensional characterization of heroin addiction vulnerability that considers not only the amount of heroin consumed but also how heroin consumption is distributed over time and its relationship with subsequent addiction-related behaviors.

The occurrence of rapid infusion bouts may be particularly relevant given the pharmacokinetic properties of heroin. Following intravenous administration, heroin rapidly enters the brain and is metabolized to 6-monoacetylmorphine (6-MAM) and subsequently to morphine. The distinct pharmacokinetic and pharmacodynamic properties of these compounds contribute to the temporal profile of heroin’s behavioral effects [32,33]. In particular, 6-MAM appears to play a major role in the initial increase in striatal dopamine concentrations following intravenous heroin administration [34]. Previous pharmacokinetic modeling studies have shown that burst-like heroin self-administration is associated with higher estimated peak brain concentrations of heroin and 6-MAM [13,17]. In the present study, rapid bouts occurred despite the 20-s timeout, with a median inter-infusion interval of 22.9 s and frequent active lever responding during periods when heroin was unavailable. One possible explanation is that a single infusion was insufficient to produce the desired pharmacological effects in some animals. This interpretation is consistent with previous observations that rats differ in their preferred heroin dose when given the opportunity to self-administer different unit doses [35]. Unlike the burst-like consumption observed under intermittent-access conditions, rapid bouts in our study occurred within prolonged periods of sustained heroin self-administration. Consequently, the pharmacological effects of these bouts may differ depending on the concentrations of heroin and its metabolites already present in the brain. Although brain drug concentrations were not measured in the present study, these observations raise the possibility that rapid infusion bouts reflect individual differences in the regulation of heroin intake.

One particularly interesting observation was that rapid infusion bouts emerged early during heroin self-administration and did not account for the progressive escalation of heroin intake. Escalation of heroin consumption under extended-access conditions has been associated with the development of opioid dependence, decreased sensitivity of brain reward systems, and increased motivation for heroin [2,36,37]. Furthermore, experimental evidence indicates that opioid withdrawal can enhance the motivational properties of heroin and promote its consumption [36,38]. In the present study, nearly half of the rats subsequently classified as high-bout exhibited rapid infusion bouts during the first self-administration session, and the number of infusions occurring within bouts remained relatively unchanged as total heroin intake escalated. Instead, escalation was predominantly attributable to increased heroin consumption outside bouts. These findings raise the possibility that rapid-bout consumption and escalation of heroin intake reflect different behavioral processes. Individual differences in the propensity to escalate heroin intake have previously been reported, although behavioral traits such as impulsivity did not predict these differences [39]. Whether the early emergence of rapid infusion bouts reflects pre-existing differences in sensitivity to the reinforcing effects of heroin or other factors regulating drug consumption remains unknown. Future studies examining the relationship between rapid-bout consumption, opioid tolerance, and withdrawal may help distinguish the mechanisms underlying these two aspects of heroin self-administration.

Despite consuming approximately twice as much heroin and exhibiting greater motivation to obtain heroin, high-bout rats did not exhibit a corresponding increase in cue-induced heroin seeking. Previous studies have demonstrated that greater heroin exposure does not necessarily result in a proportional increase in subsequent heroin seeking. For example, increasing the heroin unit dose during self-administration increased cue-induced heroin seeking after abstinence, but further increases in heroin exposure beyond a certain dose did not produce additional increases in responding [40]. Similarly, heroin seeking after abstinence appears to depend on both the dose of heroin administered and the nature of the stimuli associated with drug availability [41]. The distinction between motivation to obtain heroin and motivation elicited by heroin-associated stimuli is important when interpreting these findings. Whereas responding under a progressive-ratio schedule measures the effort an animal will expend to obtain heroin [21], cue-induced reinstatement assesses the ability of previously drug-associated stimuli to elicit heroin seeking in the absence of drug delivery. Previous studies have demonstrated that the neural mechanisms underlying reinstatement of heroin seeking are partly distinct from those mediating the rewarding and sensitizing effects of heroin [42–44]. Furthermore, glutamatergic plasticity within the prefrontal cortex and nucleus accumbens has been implicated in cue-induced heroin seeking [45,46]. Recent extensions of the incentive-sensitization theory to opioid addiction have also emphasized the importance of temporal patterns of opioid exposure in the development of excessive incentive motivation [47]. Our findings suggest that spontaneous differences in the temporal organization of heroin consumption are differentially associated with motivation to obtain heroin and the ability of heroin-associated cues to elicit drug seeking. Thus, greater heroin consumption and motivation may not necessarily indicate greater vulnerability to cue-induced relapse.

An important finding of the present study was that heroin-taking duration was positively associated with cue-induced reinstatement after accounting for total heroin intake. This association persisted after controlling for responding during the last extinction session, suggesting that it was not simply attributable to greater responding during extinction. Previous studies have demonstrated that the duration of heroin self-administration and the nature of heroin-associated stimuli influence subsequent drug seeking [48,49]. However, relatively little is known about how the temporal distribution of drug–cue pairings within individual self-administration sessions influences the subsequent motivational properties of these stimuli. Studies of Pavlovian conditioning have demonstrated that conditioned responding depends not only on the number of stimulus–reinforcer pairings but also on the temporal intervals between them [50,51]. In our study, despite experiencing approximately twice as many heroin–cue pairings, high-bout rats did not exhibit a corresponding increase in cue-induced reinstatement. It is possible that drug–cue pairings distributed over longer periods produce different conditioned responses than those occurring in rapid succession. Consistent with the broader importance of the timing of drug exposure, experimental manipulation of inter-infusion intervals during cocaine self-administration altered subsequent cocaine seeking and neuronal activation within corticolimbic regions [52]. Alternatively, heroin consumption distributed over longer periods may result in different pharmacological adaptations from those produced by more temporally concentrated intake. The association of heroin-taking duration with PR responding and extinction responding suggests that its behavioral relevance may extend beyond conditioned heroin seeking. Further studies controlling both total heroin exposure and the temporal distribution of infusions will be necessary to distinguish the contributions of associative learning and pharmacological adaptations to these behavioral outcomes.

The identification of reproducible temporal patterns of drug consumption may have important implications for genetic studies of addiction vulnerability. Recent genome-wide association studies in HS rats have identified genetic loci associated with several aspects of heroin and cocaine self-administration [9,53]. Of particular relevance to the present study is the identification of a locus associated with inter-infusion intervals during cocaine self-administration containing several carboxylesterase genes involved in cocaine metabolism [53]. In line with these observations, we previously demonstrated substantial differences in oxycodone pharmacokinetics and addiction-like behaviors among four of the eight founder strains of the HS rat population [54]. Interestingly, BN/NHsd and WKY/N rats exhibited similar levels of oxycodone consumption and escalation of intake despite marked differences in oxycodone and oxymorphone pharmacokinetics. Genetic background has also been shown to influence oxycodone consumption, escalation of intake, and responding during timeout periods [55]. More recently, a characterization of the temporal organization of oxycodone self-administration across seven inbred rat strains revealed particularly pronounced burst-like consumption in M520/N rats, another founder strain of the HS population [56]. Together, these studies suggest that genetic factors may influence both opioid metabolism and the temporal regulation of opioid intake. In the present study, the high reliability of heroin-taking duration and bout percentage across self-administration sessions supports their inclusion as additional behavioral phenotypes in future genetic analyses. In particular, the early emergence of rapid infusion bouts raises the possibility that genetic factors associated with the initial pattern of heroin consumption may differ from those associated with the subsequent escalation of intake. Whether individual differences in heroin metabolism contribute to these behavioral patterns, and whether the two temporal measures share a genetic basis with other addiction-related behaviors, remain to be determined.

Several limitations of the present study should be considered. First, the temporal patterns of heroin self-administration emerged spontaneously rather than being experimentally manipulated, precluding causal conclusions regarding their contribution to subsequent addiction-related behaviors. Second, although the principal findings were consistent across alternative definitions of heroin-taking duration and rapid infusion bouts, these measures capture only two aspects of the temporal organization of heroin consumption. Third, the behavioral tests were conducted in a fixed sequence, which may have influenced subsequent responding. Finally, only one heroin unit dose and timeout duration were investigated, and brain concentrations of heroin and its metabolites were not measured. Future studies manipulating the temporal distribution of heroin intake while controlling total heroin exposure, combined with pharmacokinetic measurements and assessments of opioid dependence, may help elucidate the mechanisms underlying these behavioral patterns. Independent replication and genetic analyses will also be important to establish the generalizability and heritability of the temporal phenotypes identified here.

In conclusion, our findings demonstrate that the temporal organization of heroin self-administration provides information about individual differences in addiction-related behaviors that is not captured by total heroin intake alone. The early emergence of rapid infusion bouts and their limited contribution to the escalation of heroin intake suggest that these patterns of consumption may reflect different behavioral processes. Incorporating temporal measures of drug consumption into behavioral phenotyping may improve our understanding of individual vulnerability to opioid addiction and facilitate the identification of its underlying genetic and neurobiological determinants.

## Author Contributions

**MAB** contributed to data collection, data analysis, data interpretation, and manuscript preparation. **LN, MKo, TG, PC, XG, AM, JL, HC, CC, JC, WL, BO, SW, BZ, and MO** contributed to data collection. **MKa** contributed to data collection, data interpretation and critically reviewed the manuscript. **AP** critically reviewed the manuscript and secured Fundings. **GdG** conceived and designed the study, secured funding, supervised the experimental procedures, developed the analytical strategy, contributed to data analysis and interpretation, and wrote and revised the manuscript. All authors reviewed and approved the final version of the manuscript.

## Acknowledgments

The authors thank the NIDA Drug Supply Program for providing heroin.

