## Supplementary Information and Data for "Temporal patterns of heroin self-administration reveal individual differences in motivation and heroin seeking in heterogeneous stock rats"

Contents: Supplementary Methods; Supplementary Figures S1 to S4; Supplementary Tables S1 to S4.

### Supplementary Methods

#### Experimental procedures

Animals were housed in a temperature- and humidity-controlled vivarium. Heroin hydrochloride was provided by the National Institute on Drug Abuse (NIDA) Drug Supply Program and dissolved in sterile 0.9% saline. Each intravenous infusion delivered 100 µl over 3 s.

Rats were implanted with chronic intravenous catheters in the right jugular vein under isoflurane anesthesia. The catheter consisted of Micro-Renathane tubing (18 cm, 0.023-inch inner diameter, 0.037-inch outer diameter) connected to a 90° guide cannula (Plastics One), embedded in dental acrylic, secured with surgical mesh, and exteriorized through the back. Rats received flunixin (2.5 mg/kg, s.c.) and cefazolin (330 mg/kg, i.m.) and were allowed to recover for one week before the initiation of heroin self-administration. Catheters were flushed daily with heparinized saline (10 U/ml) containing cefazolin. Catheter patency was assessed by intravenous administration of Brevital sodium (1.5 mg).

Self-administration was conducted in operant chambers (29 × 24 × 19.5 cm; Med Associates, St. Albans, VT, USA) enclosed in sound-attenuating, ventilated cubicles and controlled by MED-PC software. Each chamber was equipped with two levers, a cue light above each lever, and a house light and speaker on the opposite wall. At the beginning of each self-administration session, the house light was illuminated. Following each heroin infusion, the house light was extinguished during the 20-s timeout period. Active and inactive lever responses were recorded throughout the session. Operant chambers and infusion systems were tested daily to ensure proper functioning.

#### Data set

Active and inactive lever responses, total infusion counts, and timestamps of the first 100 infusions were extracted from the MED-PC event files. Analyses included 193 rats (93 females and 100 males) distributed across five experimental cohorts (24, 40, 44, 42, and 43 rats, respectively). Seven rats did not complete the entire behavioral protocol, and one or two individual self-administration sessions were unavailable for 16 rats because of equipment malfunction, catheter disconnection, or transient illness. These animals resumed behavioral testing following resolution of the issue.

Data were available for 191 rats for progressive-ratio responding, 190 for heroin-primed reinstatement, 188 for all six extinction sessions, and 186 for cue-induced reinstatement (Supplementary Table S1). Behavioral measures were calculated using all available sessions within the specified analysis period. Missing data were not imputed. Identical sample sizes were used across nested models for each outcome. Comparisons across behavioral outcomes were conducted using the 185 rats with complete data for all four assessments.

Self-administration sessions without heroin infusions (84 of 2,867 sessions) were assigned a total intake of zero and a heroin-taking duration of 0 h. Bout percentage was assigned a value of zero for the one rat that did not self-administer heroin during sessions 10–15. Sessions terminated upon reaching the maximum of 300 infusions were retained in all applicable analyses (28 sessions, including nine during sessions 10–15).

#### Reconstruction of infusion timestamps

The MED-PC program recorded the timestamps of all lever responses and the first 100 infusions of each session with a temporal resolution of 0.1 s, together with the total number of infusions. For sessions exceeding 100 infusions, subsequent infusion timestamps were reconstructed from active lever responses occurring more than 20 s after the preceding infusion, according to the programmed timeout. Timestamp reconstruction was required for 703 of 2,867 sessions (114 rats), representing 23.1% of all infusion timestamps. During sessions 10–15, reconstruction was required for 344 of 1,131 sessions, including sessions from 42 high-bout and 48 low-bout rats but none from short-duration rats. Reconstructed timestamps accounted for 23.6% of all infusions and 55.7% of the 14,924 infusions occurring within rapid bouts during this period (Supplementary Table S4). The reconstruction procedure was validated by applying the same algorithm to active lever responses from the beginning of each session and comparing the reconstructed timestamps with the recorded timestamps. The algorithm reproduced 99.65% of the 158,176 recorded infusion timestamps and 97.57% of those occurring within rapid bouts. Discrepancies originated at inter-infusion intervals of exactly 20.0 s, reflecting the temporal resolution of the recorded data and the exclusion of responses occurring exactly 20.0 s after the preceding infusion by the reconstruction algorithm. Bout percentages calculated from recorded and reconstructed timestamps were similar (10.68% and 10.65%, respectively, within the first 100 infusions of each session). Differences in heroin-taking duration did not exceed 1 min in any of the 2,080 sessions for which all infusion timestamps were recorded. Among the 703 sessions exceeding 100 infusions, the combined number of recorded and reconstructed timestamps matched the infusion count recorded by MED-PC in 651 sessions and underestimated it by one or two infusions in the remaining 52 sessions (30 rats). Total heroin intake was calculated from the combined recorded and reconstructed infusion timestamps. Duplicate responses with identical timestamps on the same lever were counted once, affecting 0.43% of active lever responses during self-administration. To assess potential systematic differences between recorded and reconstructed timestamps, bout percentages were compared immediately before and after the 100th infusion. In the 261 sessions with at least 120 infusions, 28.9% of infusions 81–100 and 31.6% of infusions 101–120 occurred within rapid bouts. Additional sensitivity analyses were performed using bout percentages calculated exclusively from recorded infusion timestamps. The inclusion of the temporal measures accounted for an additional 4.0, 1.2, 6.8, and 11.9 percentage points of explained variance in progressive-ratio responding, heroin-primed reinstatement, extinction responding, and cue-induced reinstatement, respectively, compared with 3.6, 1.2, 6.8, and 11.7 percentage points in the primary analyses. The difference between bout percentage coefficients for cue-induced reinstatement and progressive-ratio responding was also comparable when using recorded timestamps alone ($\beta$ difference = $-0.56$, 95% CI $[-0.83, -0.22]$) and in the primary analysis ($\beta$ difference = $-0.52$, 95% CI $[-0.79, -0.18]$). These analyses indicate that the principal findings were robust to the calculation of bout percentage using only recorded infusion timestamps (Supplementary Table S4).

#### Measures and alternative definitions

Total heroin intake, heroin-taking duration, and bout percentage were calculated as described in the main Methods. To assess the robustness of the findings to the operational definitions of the temporal measures, sensitivity analyses were performed using alternative thresholds: pause durations of 15, 20, 45, and 60 min for heroin-taking duration; maximum inter-infusion intervals of 30, 60, and 90 s for rapid bouts comprising at least five consecutive infusions; and minimum bout sizes of 3, 8, and 10 consecutive infusions with inter-infusion intervals of 40 s or less. An additional analysis accounted for the dependence of heroin-taking duration on total heroin intake by calculating the difference between observed and expected heroin-taking duration. Expected duration was estimated from 500 simulated sessions in which the same number of infusions was randomly distributed throughout the 12-h session while maintaining a minimum inter-infusion interval of 20 s. In total, 11 alternative specifications of the temporal measures were evaluated (Supplementary Fig. S2A, B; Supplementary Table S3).

#### Behavioral comparisons

Heroin infusion counts (Fig. 1B) were square-root transformed and analyzed using linear mixed-effects models with sex, session, and their interaction as fixed effects and a random intercept and session slope for each rat. Lever response counts in Figs. 1C, E, F and 4B–D were log-transformed [$\log(x + 1)$]. Responding during self-administration and extinction (Fig. 1C, F) was analyzed with lever, session, and their interaction as fixed effects, random intercepts for rat, rat × lever, and rat × session, and a random session slope for each rat × lever combination. Heroin-primed and cue-induced reinstatement (Fig. 1E, F) were analyzed with lever, condition, and their interaction as fixed effects and random intercepts for rat, rat × lever, and rat × condition. The pre-prime and post-prime periods were the 2 h immediately before and after the heroin prime; the cue test was compared with the last extinction session. Active lever responding across behavioral profiles (Fig. 4B–D) was analyzed with profile, session or condition, and their interaction as fixed effects and a random intercept for each rat.

Models were fitted by restricted maximum likelihood using all available observations. Session and condition were categorical fixed effects; random session slopes were continuous. Fixed effects were evaluated using type III F tests with Satterthwaite degrees of freedom, and comparisons of estimated marginal means were adjusted using Holm’s procedure within each comparison family. Escalation was assessed by comparing sessions 1–3 with sessions 13–15; the sex difference in escalation was evaluated using the corresponding contrast on the square-root scale. Single-outcome group comparisons were performed using Mann–Whitney U or Kruskal–Wallis tests, paired comparisons using Wilcoxon signed-rank tests, and frequency comparisons using chi-square or Fisher’s exact tests, as appropriate. Associations were assessed using Spearman’s rank correlation. The mixed-effects models were evaluated during manuscript preparation and were not preregistered. Untransformed, log-transformed, and square-root-transformed linear mixed-effects models and negative binomial mixed-effects models were evaluated using residual diagnostics, variance homogeneity, and simulation-based calibration; random-effects structures were selected using the Akaike information criterion. The selected models and sensitivity analyses are described in Supplementary Table S2A.

#### Rank-based scores and nested models

Given the skewed distributions of behavioral measures, each behavioral outcome and measure of heroin consumption was subjected to a rank-based inverse normal transformation within each sex. Transformed scores were calculated as the standard normal quantile of $(r - 0.5)/n$, where $r$ represents the rank of an individual rat among the $n$ rats of the same sex. Tied observations were assigned their mean rank. For each behavioral outcome, five regression models were fitted using ordinary least squares: (1) sex and cohort; (2) sex, cohort, and total heroin intake (baseline model); (3) baseline model and heroin-taking duration; (4) baseline model and bout percentage; and (5) baseline model, heroin-taking duration, and bout percentage (joint model). The coefficient of determination ($R^2$) represented the proportion of variance explained by the entire model, including sex and cohort. Changes in $R^2$ between nested models were evaluated using F tests. Holm's correction for multiple comparisons was applied separately to the four primary tests evaluating the combined contribution of the temporal measures and the eight regression coefficients for heroin-taking duration and bout percentage across the four behavioral outcomes (Supplementary Table S2). To account for potential nonlinear associations between total heroin intake and behavioral outcomes, the rank-transformed intake measure was modeled using a natural cubic spline with four basis functions (Supplementary Fig. S2C). Additional analyses of untransformed behavioral count data were performed using negative binomial regression with a log link function. Predictors included log(total intake + 1), heroin-taking duration (h), and bout percentage, each scaled by its standard deviation, together with sex and cohort. The dispersion parameter was estimated using profile likelihood, and the contribution of individual model terms was assessed using likelihood-ratio tests (Supplementary Fig. S2D). The partial regression plot in Fig. 5D was generated by regressing heroin-taking duration and cue-induced reinstatement separately on total heroin intake, bout percentage, sex, and cohort. The resulting residuals were plotted against each other, with the slope corresponding to the regression coefficient for heroin-taking duration in the joint model. For descriptive purposes, animals were also grouped into tertiles according to residual heroin-taking duration.

#### Differences between outcomes

Joint regression models were fitted separately for each behavioral outcome using the 185 rats with complete data for all four behavioral assessments. Differences between regression coefficients across behavioral outcomes were estimated using a bootstrap procedure (5,000 resamples), in which rats were resampled within cohort and sex, and rank-based transformations and regression models were recalculated for each resample. Percentile-based 95% confidence intervals were calculated for the differences between coefficients. For both heroin-taking duration and bout percentage, the regression coefficients for cue-induced reinstatement were compared with those for progressive-ratio responding and heroin-primed reinstatement. Holm's correction for multiple comparisons was applied across the four comparisons. Differences in regression coefficients across all four behavioral outcomes were assessed using a Wald test in a combined regression model, with standard errors clustered by animal (Supplementary Table S2). These comparisons were repeated using alternative definitions of the temporal measures, with 2,000 bootstrap resamples (Supplementary Fig. S2B; Supplementary Table S3).

#### Baseline-adjusted reinstatement and extinction responding

Regression models for heroin-primed and cue-induced reinstatement were repeated with rank-transformed baseline responding as an additional covariate. Baseline responding was defined as the number of active lever presses during the 2 h preceding the heroin prime or during the last extinction session for heroin-primed and cue-induced reinstatement, respectively (Supplementary Fig. S4B, C). Changes in extinction responding across the six sessions were analyzed using a linear mixed-effects model of rank-transformed active lever responses. Fixed effects included session (coded from 0 to 5), total heroin intake, heroin-taking duration, bout percentage, their respective interactions with session, sex, and cohort. The model included a random intercept and slope for each rat. The main effect of each intake measure represented its association with responding during the first extinction session, whereas its interaction with session represented the change in this association across successive extinction sessions (Supplementary Fig. S4A).

#### Leave-one-cohort-out cross-validation

Predictive performance was evaluated using leave-one-cohort-out cross-validation, in which models were fitted to four cohorts (training set) and evaluated in the remaining cohort (test set). Rank-based inverse normal transformations within sex and regression coefficients were estimated exclusively from the training cohorts. Predictors and behavioral outcomes in the held-out cohort were transformed using linear interpolation between the ordered observations from the training cohorts, with values outside the training range assigned the corresponding boundary scores. Predictions for the held-out cohort were calculated using the unweighted mean of the training cohort effects. No model tuning was performed. The proportion of variance explained in held-out animals was calculated as 1 − SSE(model)/SSE(model including sex and the mean cohort effect), where SSE represents the sum of squared errors pooled across the five held-out cohorts (Fig. 5B; Supplementary Table S2). The 95% confidence intervals for differences in explained variance between models were estimated by repeating the entire cross-validation procedure in 2,000 bootstrap samples, with animals resampled within cohort and sex. The analysis was repeated with total heroin intake modeled using a natural cubic spline with three basis functions. Spline knots were determined exclusively from the training cohorts, and intake values in the held-out cohort were restricted to the training range. Because all five cohorts were tested in the same laboratory using an identical experimental protocol, this procedure constitutes internal cross-validation.

#### Cohort-specific regression analyses

Regression models were also fitted separately for each cohort, with rank-based inverse normal transformations performed within each sex and cohort and sex included as a covariate. Regression coefficients from the five cohorts were combined using a DerSimonian–Laird random-effects model, and between-cohort heterogeneity was quantified using the $I^2$ statistic (Fig. 5E; Supplementary Fig. S3; Supplementary Table S3).

#### Simulation and reliability of rapid infusion bouts

To determine whether rapid infusion bouts occurred more frequently than expected based on the rate of heroin intake alone, infusion timestamps were randomly distributed within successive 10-min intervals while preserving the observed number of infusions within each interval and a minimum inter-infusion interval of 20 s. Each available self-administration session during sessions 10–15 was simulated 1,000 times for all 193 rats. The observed bout percentage for each rat was compared with the 95th percentile of its simulated distribution. Under the null model, no more than 5% of the 190 rats with at least five infusions (9.5 rats) would be expected to exceed this threshold by chance. Sensitivity analyses were performed using simulation windows of 30 and 60 min. The percentage of infusions expected to occur in rapid bouts decreased from 3.08% with 10-min windows to 0.93% and 0.52% with 30- and 60-min windows, respectively, compared with the observed value of 16.1%. The number of rats whose observed bout percentage exceeded the 95th percentile of their simulated distribution was 67, 70, and 71 for the 10-, 30-, and 60-min windows, respectively. Additional analyses were performed using nonoverlapping subsets of self-administration sessions. Rats with more than 10% of their infusions occurring in rapid bouts during odd-numbered sessions (11, 13, and 15) were evaluated against their simulated distributions during even-numbered sessions (10, 12, and 14), and vice versa (Supplementary Fig. S2E). Split-half reliability was assessed using Spearman's rank correlation between measures obtained during odd- and even-numbered sessions, with Spearman–Brown correction and bootstrap 95% confidence intervals (Fig. 3B).

#### Statistical software and data presentation

Statistical analyses were performed using Python (version 3.13.18) with NumPy (2.5.3), pandas (3.0.5), SciPy (1.18.1), and statsmodels (0.15.0). Figures were generated using Matplotlib (3.11.2). All statistical tests were two-sided, and statistical significance was defined as $p < 0.05$, with correction for multiple comparisons where appropriate. Longitudinal data and group summaries are presented as mean ± SEM, with individual data points where appropriate. Effect sizes and regression estimates are presented with 95% confidence intervals. Mixed-effects models for Figs. 1 and 4B–D were fitted in R (version 4.3.3) using lme4 (1.1-35.1), lmerTest (3.1-3), and emmeans (1.10.0). Negative binomial mixed-effects models were fitted using glmmTMB (1.1.8).

#### Comparisons of the profiles

Differences between high-bout and low-bout rats were quantified using Hedges' g, calculated from untransformed behavioral data, with 95% confidence intervals estimated by bootstrapping (5,000 resamples). For progressive-ratio responding, behavioral profiles were defined using self-administration sessions 10–12 to ensure that classification was based exclusively on sessions preceding the PR test. The difference in standardized effect sizes between cue-induced reinstatement and progressive-ratio responding was evaluated in rats with complete data for all four behavioral outcomes. Behavioral profiles were initially defined using sessions 10–15 for both outcomes (43 high-bout and 103 low-bout rats), and a bootstrap confidence interval was calculated for the difference between effect sizes. To assess the influence of the classification period, this comparison was repeated using behavioral profiles defined exclusively from sessions 10–12 for both outcomes (38 high-bout and 110 low-bout rats). Although 13 of the 193 rats differed in their classification between the two periods, the results of the statistical comparison remained consistent (Supplementary Table S2).

### Supplementary Figures

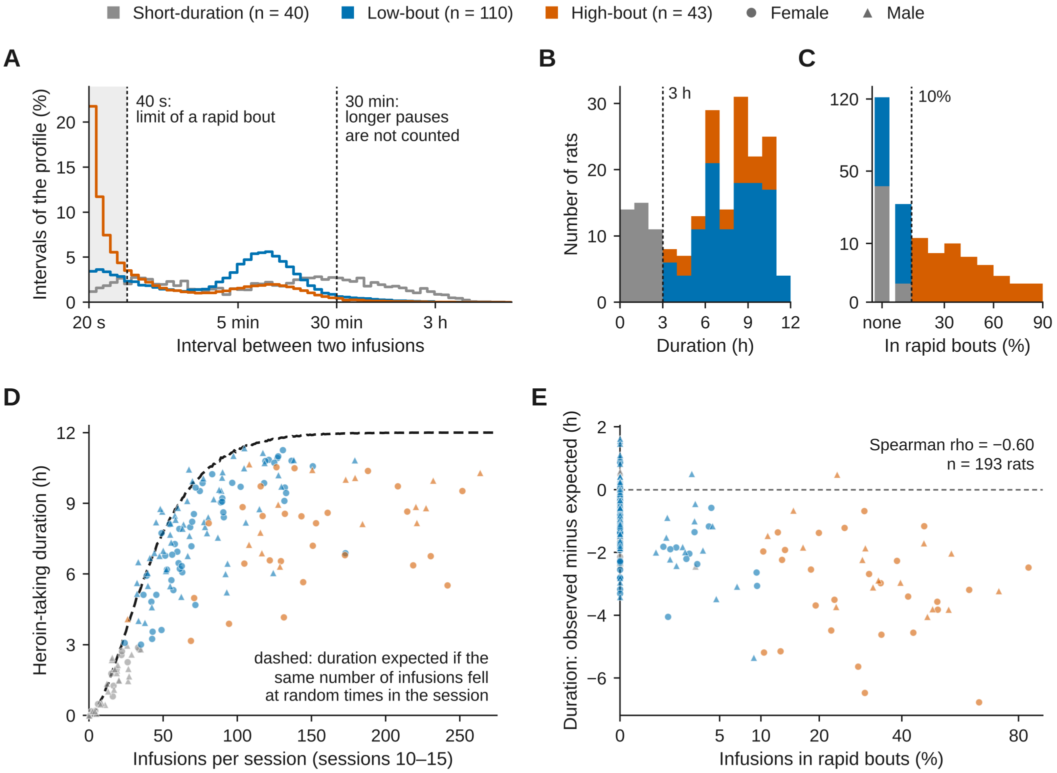


**Supplementary Fig. S1. Characterization of the temporal measures of heroin self-administration.** (**A**) Distribution of inter-infusion intervals during sessions 10–15 for each behavioral profile, expressed as a percentage of all inter-infusion intervals within each profile. Median inter-infusion intervals were 10.04, 5.54, and 0.61 min for short-duration, low-bout, and high-bout rats, respectively. The horizontal axis is displayed on a logarithmic scale. Dashed lines indicate the maximum inter-infusion interval defining rapid bouts (40 s) and the threshold above which pauses were excluded from heroin-taking duration (30 min). The shaded area indicates inter-infusion intervals of 20–40 s. (**B**) Distribution of heroin-taking duration across rats ($n = 193$). The dashed line indicates the 3-h threshold used to define behavioral profiles. (**C**) Distribution of bout percentage across rats ($n = 193$). The first bar represents rats without rapid infusion bouts during sessions 10–15 (122 of 193 rats). The dashed line indicates the 10% threshold used to distinguish low-bout and high-bout rats. The vertical axis is displayed on a square-root scale. (**D**) Relationship between total heroin intake and heroin-taking duration (Spearman's $\rho = 0.772$, $n = 193$, $p < 0.0001$). The correlation remained significant when short-duration rats were excluded ($\rho = 0.546$, $n = 153$, $p < 0.0001$). The dashed curve represents the expected heroin-taking duration calculated from 500 simulated 12-h sessions for each infusion count, with infusions randomly distributed throughout the session while preserving the minimum 20-s inter-infusion interval. (**E**) Relationship between bout percentage and the difference between observed and expected heroin-taking duration (Spearman's $\rho = -0.604$, $n = 193$, $p < 0.0001$). Greater bout percentages were associated with shorter heroin-taking durations than expected based on total heroin intake. Bout percentage is displayed on a square-root scale. All measures were calculated from sessions 10–15. In D and E, each symbol represents an individual rat (circles, females; triangles, males). Colors indicate behavioral profiles: short-duration (grey, $n = 40$), low-bout (blue, $n = 110$), and high-bout (orange, $n = 43$). All p values are uncorrected for multiple comparisons.

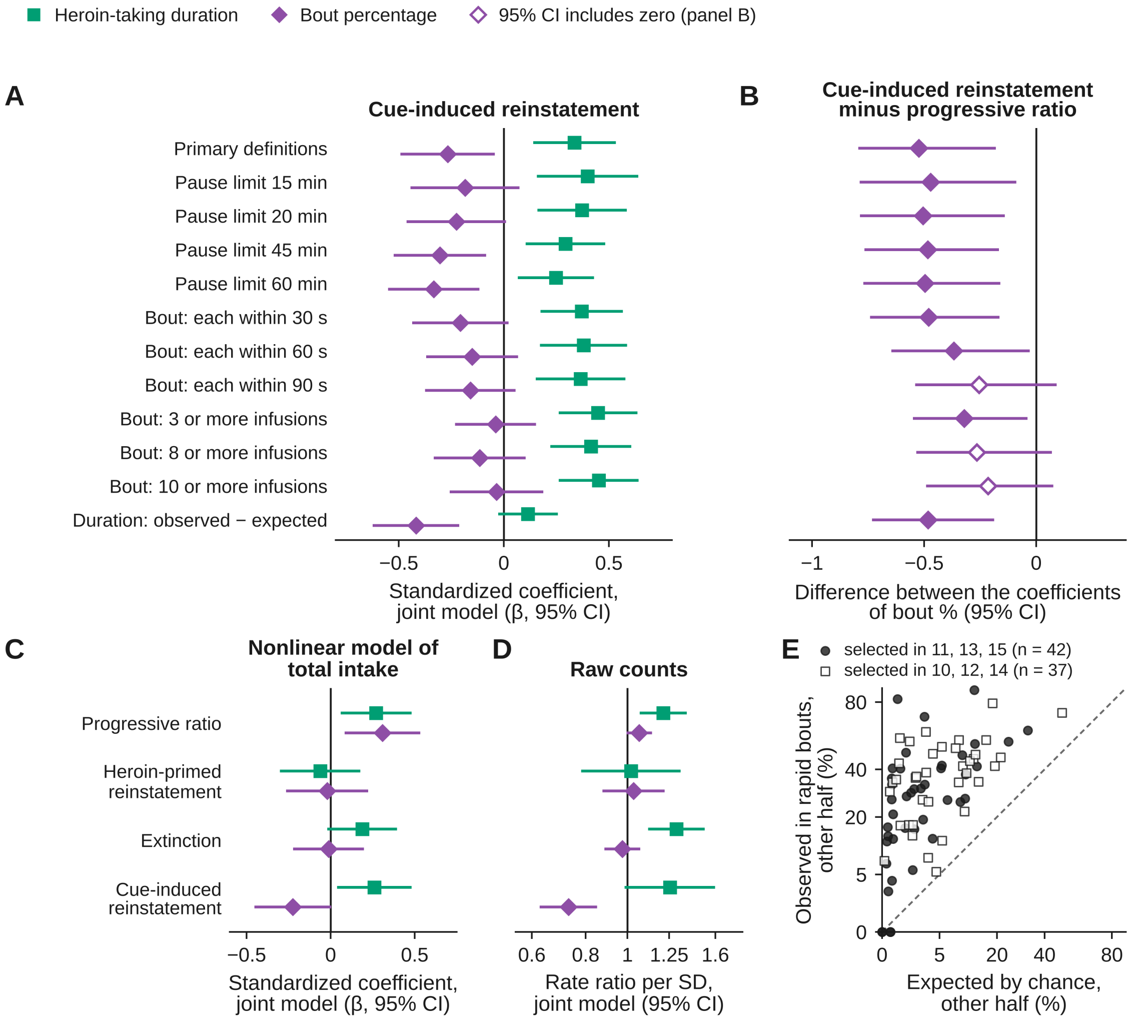


**Supplementary Fig. S2. Sensitivity analyses of temporal patterns of heroin self-administration and their associations with addiction-related behaviors.** (**A**) Standardized regression coefficients for heroin-taking duration (green squares) and bout percentage (purple diamonds) in the joint model of cue-induced reinstatement using alternative definitions of the temporal measures ($n = 186$). Error bars represent 95% confidence intervals (CIs). Each row represents a different definition, with the primary definition shown in the first row. In the last row, heroin-taking duration was replaced by the difference between observed and expected duration based on total heroin intake. Across the 11 alternative definitions, inclusion of both temporal measures increased the variance explained in cue-induced reinstatement by 8.9–11.8 percentage points (all $p < 0.0001$, nested-model F tests). Heroin-taking duration coefficients were positive across all 11 alternative definitions ($p < 0.05$ in 10 of 11), whereas bout percentage coefficients were negative across all definitions ($p < 0.05$ in 3 of 11). (**B**) Differences between bout percentage coefficients for cue-induced reinstatement and progressive-ratio (PR) responding across alternative definitions of the temporal measures, calculated in rats with complete data for all four behavioral outcomes ($n = 185$). Error bars represent bootstrap 95% CIs (2,000 resamples). All estimated differences were negative, with CIs excluding zero for eight of the 11 alternative definitions. Filled symbols indicate CIs excluding zero, whereas open symbols indicate CIs including zero.

**Supplementary Fig. S2 (continued).** (**C**) Standardized regression coefficients for heroin-taking duration and bout percentage across the four behavioral outcomes when total heroin intake was modeled nonlinearly using a natural cubic spline. Inclusion of both temporal measures increased the variance explained in PR responding ($F(2, 180) = 4.63$, $p = 0.011$; $n = 191$) and cue-induced reinstatement ($F(2, 175) = 8.99$, $p = 0.0002$; $n = 186$), but not heroin-primed reinstatement ($F(2, 179) = 0.14$, $p = 0.871$; $n = 190$) or extinction responding ($F(2, 177) = 2.25$, $p = 0.108$; $n = 188$). In the joint model of cue-induced reinstatement, heroin-taking duration was positively associated with responding ($\beta = 0.26$, 95% CI [0.04, 0.48], $t(175) = 2.32$, $p = 0.022$), whereas the negative coefficient for bout percentage did not reach statistical significance ($\beta = -0.23$, 95% CI [$-0.454$, 0.003], $t(175) = -1.94$, $p = 0.053$). (**D**) Associations between the temporal measures and behavioral outcomes using negative binomial regression of untransformed count data, expressed as rate ratios per standard deviation with 95% CIs. Likelihood-ratio tests revealed that inclusion of both temporal measures improved model fit for PR responding ($\chi^2(2) = 9.10$, $p = 0.011$), extinction responding ($\chi^2(2) = 14.77$, $p = 0.0006$), and cue-induced reinstatement ($\chi^2(2) = 27.74$, $p < 0.0001$), but not heroin-primed reinstatement ($\chi^2(2) = 0.15$, $p = 0.930$). In the joint model of cue-induced reinstatement, the rate ratio was 1.25 for heroin-taking duration (95% CI [0.99, 1.60], $z = 1.84$, $p = 0.066$) and 0.73 for bout percentage (95% CI [0.63, 0.85], $z = -4.02$, $p < 0.0001$). The horizontal axis is displayed on a logarithmic scale. (**E**) Comparison of observed and expected bout percentages using nonoverlapping subsets of self-administration sessions. Rats with more than 10% of their infusions occurring in rapid bouts during sessions 11, 13, and 15 were evaluated during sessions 10, 12, and 14 (filled circles; $n = 42$), and vice versa (open squares; $n = 37$). Observed bout percentages exceeded expected values in both comparisons (Wilcoxon signed-rank tests, $W = 3$, $p < 0.0001$ and $W = 0$, $p < 0.0001$, respectively). Observed bout percentages exceeded the 95th percentile of the corresponding simulated distributions in 38 of 42 and 36 of 37 rats, respectively. Each symbol represents the observed and expected bout percentage of an individual rat during the sessions not used for selection. The dashed line indicates the line of equality. Both axes are displayed on a square-root scale. All p values in this figure are uncorrected for multiple comparisons.

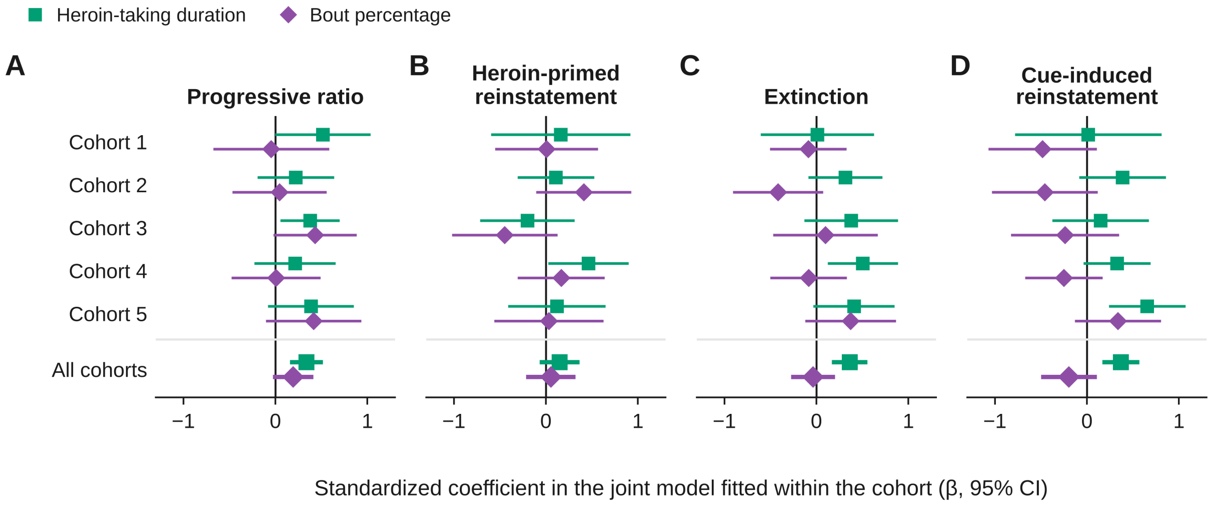


**Supplementary Fig. S3. Associations between temporal measures of heroin self-administration and addiction-related behaviors across cohorts.** (**A–D**) Standardized regression coefficients for heroin-taking duration (green squares) and bout percentage (purple diamonds) estimated separately within each cohort using the joint model, which included total heroin intake, heroin-taking duration, bout percentage, and sex. Regression analyses were performed using within-sex rank-based standardized scores calculated separately for each cohort. Coefficients are presented with 95% confidence intervals (CIs). The bottom row of each panel represents the pooled estimates obtained using a DerSimonian–Laird random-effects model across the five cohorts. (**A**) Progressive-ratio responding ($n = 191$). The pooled coefficient for heroin-taking duration was positive ($\beta = 0.34$, 95% CI $[0.16, 0.52]$, $z = 3.68$, $p = 0.0002$), whereas the coefficient for bout percentage was not statistically significant ($\beta = 0.19$, 95% CI $[-0.03, 0.41]$, $z = 1.71$, $p = 0.087$). No significant between-cohort heterogeneity was detected for heroin-taking duration ($Q(4) = 1.26$, $p = 0.867$, $I^2 = 0\%$) or bout percentage ($Q(4) = 3.48$, $p = 0.481$, $I^2 = 0\%$). (**B**) Heroin-primed reinstatement ($n = 190$). Neither the pooled coefficient for heroin-taking duration ($\beta = 0.15$, 95% CI $[-0.07, 0.37]$, $z = 1.33$, $p = 0.184$) nor that for bout percentage ($\beta = 0.05$, 95% CI $[-0.22, 0.32]$, $z = 0.38$, $p = 0.702$) was statistically significant. No significant between-cohort heterogeneity was detected for heroin-taking duration ($Q(4) = 4.10$, $p = 0.393$, $I^2 = 2.4\%$) or bout percentage ($Q(4) = 5.34$, $p = 0.254$, $I^2 = 25.1\%$). (**C**) Extinction responding ($n = 188$). The pooled coefficient for heroin-taking duration was positive ($\beta = 0.36$, 95% CI $[0.17, 0.55]$, $z = 3.65$, $p = 0.0003$), whereas the coefficient for bout percentage was not statistically significant ($\beta = -0.04$, 95% CI $[-0.28, 0.20]$, $z = -0.31$, $p = 0.760$). No significant between-cohort heterogeneity was detected for heroin-taking duration ($Q(4) = 2.12$, $p = 0.714$, $I^2 = 0\%$) or bout percentage ($Q(4) = 5.64$, $p = 0.227$, $I^2 = 29.1\%$). (**D**) Cue-induced reinstatement ($n = 186$). Heroin-taking duration coefficients were positive in all five cohorts, with a significant pooled estimate ($\beta = 0.37$, 95% CI $[0.17, 0.57]$, $z = 3.60$, $p = 0.0003$). Bout percentage coefficients were negative in four of the five cohorts, but the pooled estimate was not statistically significant ($\beta = -0.20$, 95% CI $[-0.50, 0.11]$, $z = -1.27$, $p = 0.203$). No significant between-cohort heterogeneity was detected for heroin-taking duration ($Q(4) = 3.59$, $p = 0.464$, $I^2 = 0\%$) or bout percentage ($Q(4) = 7.32$, $p = 0.120$, $I^2 = 45.4\%$). All p values are uncorrected for multiple comparisons. Additional statistical results are provided in Supplementary Table S3. Cohort-specific coefficients for the association between heroin-taking duration and cue-induced reinstatement are also presented in Fig. 5E.

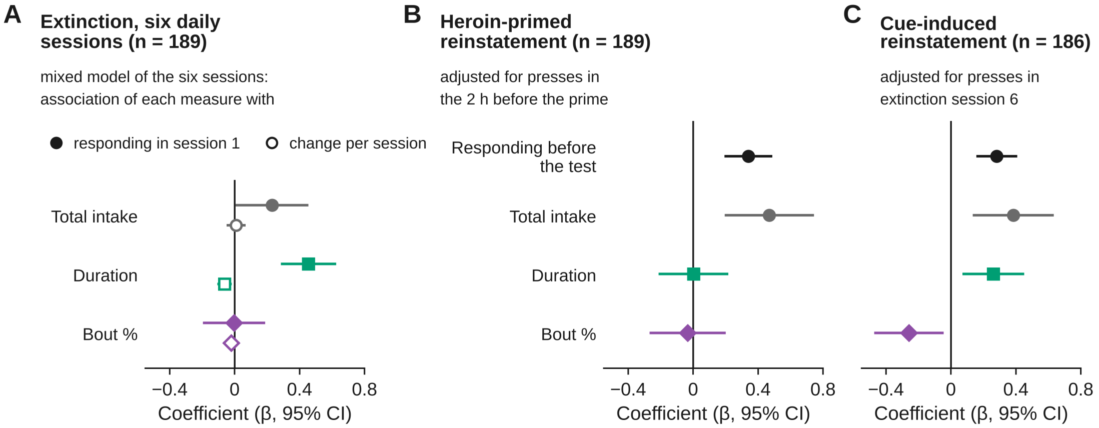


**Supplementary Fig. S4. Associations of heroin intake and temporal measures with extinction responding and baseline-adjusted reinstatement.** (**A**) Linear mixed-effects model of active lever responding across the six daily extinction sessions ($n = 189$ rats; 1,133 observations). The model included total heroin intake, heroin-taking duration, bout percentage, session, and their respective interactions with session, adjusted for sex and cohort, with a random intercept and session slope for each rat. Filled symbols represent the associations of total heroin intake, heroin-taking duration, and bout percentage with responding during the first extinction session. Total heroin intake ($\beta = 0.231$, 95% CI [0.006, 0.455], $z = 2.01$, $p = 0.044$) and heroin-taking duration ($\beta = 0.455$, 95% CI [0.285, 0.625], $z = 5.24$, $p < 0.0001$), but not bout percentage ($\beta = -0.003$, 95% CI [−0.194, 0.189], $z = -0.03$, $p = 0.978$), were positively associated with responding during the first extinction session. Open symbols represent the change in these associations across successive sessions. The association between heroin-taking duration and extinction responding decreased across sessions (session × duration: $\beta = -0.062$, 95% CI [−0.106, −0.017], $z = -2.72$, $p = 0.0066$). Neither the session × total intake ($\beta = 0.009$, 95% CI [−0.049, 0.068], $z = 0.31$, $p = 0.759$) nor the session × bout percentage interaction ($\beta = -0.020$, 95% CI [−0.071, 0.030], $z = -0.80$, $p = 0.423$) was statistically significant. (**B**) Heroin-primed reinstatement adjusted for active lever responding during the 2 h preceding the heroin prime ($n = 189$). The inclusion of heroin-taking duration and bout percentage did not significantly increase the variance explained beyond total heroin intake, sex, cohort, and pre-prime responding (0.04 percentage points; $F(2, 179) = 0.06$, $p = 0.942$). In the joint model, responding before the heroin prime ($\beta = 0.340$, 95% CI [0.193, 0.487], $t(179) = 4.57$, $p < 0.0001$) and total heroin intake ($\beta = 0.470$, 95% CI [0.195, 0.744], $t(179) = 3.38$, $p = 0.0009$) were positively associated with heroin-primed reinstatement. Neither heroin-taking duration ($\beta = 0.002$, 95% CI [−0.213, 0.218], $t(179) = 0.02$, $p = 0.983$) nor bout percentage ($\beta = -0.033$, 95% CI [−0.268, 0.201], $t(179) = -0.28$, $p = 0.780$) was significantly associated with responding. (**C**) Cue-induced reinstatement adjusted for active lever responding during the last extinction session ($n = 186$). The inclusion of heroin-taking duration and bout percentage increased the variance explained from 41.8% to 49.9%, accounting for an additional 8.1 percentage points beyond total heroin intake, sex, cohort, and extinction responding ($F(2, 176) = 14.19$, $p < 0.0001$). In the joint model, responding during the last extinction session ($\beta = 0.282$, 95% CI [0.157, 0.408], $t(176) = 4.43$, $p < 0.0001$), total heroin intake ($\beta = 0.384$, 95% CI [0.135, 0.634], $t(176) = 3.04$, $p = 0.0027$), and heroin-taking duration ($\beta = 0.261$, 95% CI [0.071, 0.451], $t(176) = 2.71$, $p = 0.0074$) were positively associated with cue-induced reinstatement, whereas bout percentage was negatively associated with responding ($\beta = -0.258$, 95% CI [−0.472, −0.044], $t(176) = -2.38$, $p = 0.0182$). All regression analyses were performed using rank-based standardized behavioral scores. Regression coefficients are presented with 95% confidence intervals. All p values are uncorrected for multiple comparisons.

### Supplementary Tables

#### Supplementary Table S1. Animals and data availability.

| | Cohort 1 | Cohort 2 | Cohort 3 | Cohort 4 | Cohort 5 | All |
| --- | --- | --- | --- | --- | --- | --- |
| Rats analyzed (females / males) | 24 (12 / 12) | 40 (18 / 22) | 44 (22 / 22) | 42 (20 / 22) | 43 (21 / 22) | 193 (93 / 100) |
| Rats that died before session 12 (not analyzed) | 0 | 1 | 0 | 2 | 1 | 4 |
| **Rats with data (n)** | | | | | | |
| All 15 self-administration sessions | 9 | 39 | 43 | 42 | 41 | 174 |
| Progressive ratio | 24 | 40 | 44 | 42 | 41 | 191 |
| Heroin-primed reinstatement | 24 | 40 | 43 | 42 | 41 | 190 |
| Extinction, all six sessions | 23 | 39 | 43 | 42 | 41 | 188 |
| Cue-induced reinstatement | 24 | 39 | 43 | 39 | 41 | 186 |
| All four outcomes | 23 | 39 | 43 | 39 | 41 | 185 |
| **Incomplete records among the rats analyzed (n)** | | | | | | |
| No data after a given point of the procedure | 0 | 1 | 1 | 3 | 2 | 7 |
| One or two individual self-administration sessions missing, with later data | 15 | 1 | 0 | 0 | 0 | 16 |
| **Descriptive profile, sessions 10 to 15 (n)** | | | | | | |
| Short-duration / low-bout / high-bout | 8 / 12 / 4 | 12 / 20 / 8 | 3 / 29 / 12 | 8 / 25 / 9 | 9 / 24 / 10 | 40 / 110 / 43 |
| **Heroin intake, sessions 10 to 15 (mean ± SEM)** | | | | | | |
| Infusions per session | 58.5 ± 9.2 | 70.2 ± 9.6 | 99.8 ± 8.8 | 81.6 ± 7.8 | 85.5 ± 9.8 | 81.4 ± 4.2 |
| Heroin-taking duration (h) | 5.3 ± 0.8 | 5.7 ± 0.5 | 7.8 ± 0.4 | 6.8 ± 0.5 | 6.5 ± 0.5 | 6.5 ± 0.2 |
| Infusions in rapid bouts (%) | 7.1 ± 3.3 | 7.9 ± 2.6 | 9.7 ± 2.8 | 6.2 ± 1.9 | 8.6 ± 2.6 | 8.0 ± 1.2 |

Analyses included 193 rats that completed at least 12 heroin self-administration sessions. Animals were included in each analysis if the corresponding behavioral outcome and data from at least one self-administration session within the specified analysis period were available. Missing data were not imputed. Seven rats died before completing the entire behavioral protocol. Missing individual sessions in animals that subsequently resumed behavioral testing were attributable to equipment malfunction, catheter disconnection, or transient illness. Heroin-primed reinstatement data were available for 190 rats, of which 189 also had corresponding pre-prime extinction data. Extinction data were available for at least one session in 189 rats (188 completed all six sessions); mixed-effects models used all available observations.

### Supplementary Table S2. Primary statistical analyses.

| A. Behavioral mixed-effects models (Figs. 1 and 4B–D) | Rats (n) | Test statistic | p | Holm p (family size) |
|---|---|---|---|---|
| **Fig. 1B. Heroin infusions per session: Sex × Session (15 sessions). 193 rats (93 females, 100 males), 2,867 sessions** | | | | |
| Sex | 193 | $F(1, 191.0) = 1.38$ | 0.242 | – |
| Session | 193 | $F(14, 1,714.7) = 26.34$ | $< 0.0001$ | – |
| Sex × Session | 193 | $F(14, 1,714.7) = 1.11$ | 0.346 | – |
| Sessions 13–15 − sessions 1–3 (50.9 → 83.0 infusions per session; higher in 137 of 190 rats)[a] | 190 | $t(209.6) = 8.80$ | $< 0.0001$ | $< 0.0001$ (1) |
| Sessions 13–15 − sessions 1–3, females (50.7 → 93.9) | 91 | $t(209.9) = 7.98$ | $< 0.0001$ | $< 0.0001$ (2) |
| Sessions 13–15 − sessions 1–3, males (51.2 → 73.0) | 99 | $t(209.4) = 4.40$ | $< 0.0001$ | $< 0.0001$ (2) |
| Males − females, change from sessions 1–3 to sessions 13–15 | 99 / 91 | $t(209.6) = -2.69$ | 0.00769 | 0.00769 (1) |
| Each of sessions 2–15 − session 1, sexes averaged | 174–192 | $t = 5.49$ to $14.64$ (df 317.1 to 2,622.6) | all $< 0.0001$ | all $< 0.0001$ (14) |
| Males − females at each of the 15 sessions | 88–100 / 87–93 | $t = -2.17$ to $0.96$ (df 282.2 to 355.3) | 1 of 15 $< 0.05$ | all $\geq 0.47$ (15) |
| **Fig. 1C. Lever presses per self-administration session: Lever × Session (15 sessions). 193 rats, 5,734 observations** | | | | |
| Lever | 193 | $F(1, 192.5) = 695.48$ | $< 0.0001$ | – |
| Session | 193 | $F(14, 2,173.8) = 13.63$ | $< 0.0001$ | – |
| Lever × Session | 193 | $F(14, 2,039.8) = 19.83$ | $< 0.0001$ | – |
| Active − inactive lever at each of the 15 sessions | 175–193 | $t = 6.84$ to $23.03$ (df 322.9 to 511.7) | all $< 0.0001$ | all $< 0.0001$ (15) |
| Each of sessions 2–15 − session 1, active lever | 174–192 | $t = 5.70$ to $14.40$ (df 659.0 to 5,033.5) | all $< 0.0001$ | all $< 0.0001$ (28) |
| Each of sessions 2–15 − session 1, inactive lever | 174–192 | $t = -6.20$ to $-1.39$ (df 659.0 to 5,033.5) | 13 of 14 $< 0.05$ | 12 of 14 $< 0.05$; session 5: 0.16; session 9: 0.07 (28) |
| **Fig. 1E. Heroin-primed reinstatement: Lever × Condition (2 h before and 2 h after the prime). 189 rats, 756 observations** | | | | |
| Lever | 189 | $F(1, 188.0) = 359.48$ | $< 0.0001$ | – |
| Condition | 189 | $F(1, 188.0) = 146.77$ | $< 0.0001$ | – |
| Lever × Condition | 189 | $F(1, 188.0) = 36.50$ | $< 0.0001$ | – |
| After − before the prime, active lever (3.4 → 11.6 presses; higher in 148 of 189 rats)[a] | 189 | $t(351.3) = 13.30$ | $< 0.0001$ | $< 0.0001$ (4) |
| After − before the prime, inactive lever (0.8 → 2.2) | 189 | $t(351.3) = 5.97$ | $< 0.0001$ | $< 0.0001$ (4) |
| Active − inactive lever, before the prime | 189 | $t(360.9) = 10.90$ | $< 0.0001$ | $< 0.0001$ (4) |
| Active − inactive lever, after the prime | 189 | $t(360.9) = 18.52$ | $< 0.0001$ | $< 0.0001$ (4) |

### Supplementary Table S2 (continued).

| A. Behavioral mixed-effects models (Figs. 1 and 4B–D) | Rats (n) | Test statistic | p | Holm p (family size) |
| --- | --- | --- | --- | --- |
| **Fig. 1F. Extinction, both levers: Lever × Session (six daily sessions). 189 rats, 2,265 observations** | | | | |
| Lever | 189 | $F(1, 186.1) = 645.90$ | $< 0.0001$ | – |
| Session | 189 | $F(5, 848.6) = 13.29$ | $< 0.0001$ | – |
| Lever × Session | 189 | $F(5, 701.9) = 1.73$ | 0.126 | – |
| Active − inactive lever at each of the 6 sessions | 188–189 | t = 16.77 to 18.46 (df 334.2 to 660.8) | all $< 0.0001$ | all $< 0.0001$ (6) |
| Session 2 − session 1, active lever | 189 | $t(1,439.9) = −3.73$ | 0.000198 | 0.00138 (10) |
| Session 3 − session 1, active lever | 188 | $t(1,618.3) = −1.47$ | 0.141 | 0.364 (10) |
| Session 4 − session 1, active lever | 189 | $t(1,674.7) = −6.07$ | $< 0.0001$ | $< 0.0001$ (10) |
| Session 5 − session 1, active lever | 189 | $t(1,292.8) = −1.80$ | 0.0726 | 0.291 (10) |
| Session 6 − session 1, active lever (12.7 → 8.7 presses; lower in 115 of 189 rats)[a] | 189 | $t(763.0) = −5.49$ | $< 0.0001$ | $< 0.0001$ (10) |
| Session 2 − session 1, inactive lever | 188 | $t(1,444.3) = −2.92$ | 0.0035 | 0.0175 (10) |
| Session 3 − session 1, inactive lever | 187 | $t(1,621.6) = −1.55$ | 0.121 | 0.364 (10) |
| Session 4 − session 1, inactive lever | 188 | $t(1,676.0) = −4.23$ | $< 0.0001$ | 0.000201 (10) |
| Session 5 − session 1, inactive lever | 188 | $t(1,293.8) = 0.47$ | 0.637 | 0.637 (10) |
| Session 6 − session 1, inactive lever (3.6 → 2.1) | 188 | $t(764.5) = −3.15$ | 0.00172 | 0.0103 (10) |
| **Fig. 1F. Cue-induced reinstatement: Lever × Condition (extinction session 6 and cue test). 189 rats, 750 observations** | | | | |
| Lever | 189 | $F(1, 187.1) = 559.06$ | $< 0.0001$ | – |
| Condition | 189 | $F(1, 184.3) = 49.21$ | $< 0.0001$ | – |
| Lever × Condition | 189 | $F(1, 186.2) = 27.47$ | $< 0.0001$ | – |
| Cue test − extinction session 6, active lever (8.9 → 20.7 presses; higher in 135 of 186 rats)[a] | 186 | $t(313.3) = 8.73$ | $< 0.0001$ | $< 0.0001$ (4) |
| Cue test − extinction session 6, inactive lever (2.2 → 3.3) | 186 | $t(313.3) = 3.10$ | 0.00212 | 0.00212 (4) |
| Active − inactive lever, extinction session 6 | 189 | $t(341.2) = 16.06$ | $< 0.0001$ | $< 0.0001$ (4) |
| Active − inactive lever, cue test | 186 | $t(342.9) = 22.10$ | $< 0.0001$ | $< 0.0001$ (4) |

### Supplementary Table S2 (continued).

| A. Behavioral mixed-effects models (Figs. 1 and 4B–D) | Rats (n) | Test statistic | p | Holm p (family size) |
| --- | --- | --- | --- | --- |
| **Fig. 4B. Heroin-primed reinstatement, active lever: Profile × Condition (2 h before and 2 h after the prime). 190 rats (40 short-duration, 107 low-bout, 43 high-bout), 379 observations** | | | | |
| Profile | 190 | $F(2, 187.0) = 36.26$ | $< 0.0001$ | – |
| Condition | 190 | $F(1, 186.8) = 137.27$ | $< 0.0001$ | – |
| Profile × Condition | 190 | $F(2, 186.7) = 4.33$ | 0.0145 | – |
| After − before the prime, short-duration (1.1 → 5.4) | 39 | $t(188.0) = 4.00$ | $< 0.0001$ | $< 0.0001$ (3) |
| After − before the prime, low-bout (4.0 → 11.3) | 107 | $t(185.8) = 9.37$ | $< 0.0001$ | $< 0.0001$ (3) |
| After − before the prime, high-bout (4.2 → 17.9) | 43 | $t(185.8) = 8.39$ | $< 0.0001$ | $< 0.0001$ (3) |
| Low-bout − short-duration, before the prime | 107 / 39 | $t(344.7) = 5.42$ | $< 0.0001$ | $< 0.0001$ (6) |
| High-bout − short-duration, before the prime | 43 / 39 | $t(344.2) = 4.27$ | $< 0.0001$ | $< 0.0001$ (6) |
| High-bout − low-bout, before the prime | 43 / 107 | $t(342.9) = -0.38$ | 0.701 | 0.701 (6) |
| Low-bout − short-duration, after the prime | 107 / 40 | $t(342.9) = 7.18$ | $< 0.0001$ | $< 0.0001$ (6) |
| High-bout − short-duration, after the prime | 43 / 40 | $t(342.9) = 7.76$ | $< 0.0001$ | $< 0.0001$ (6) |
| High-bout − low-bout, after the prime | 43 / 107 | $t(342.9) = 2.07$ | 0.0392 | 0.0785 (6) |
| Low-bout − short-duration, change from before to after the prime | 107 / 39 | $t(187.4) = 1.44$ | 0.152 | 0.152 (3) |
| High-bout − short-duration, change from before to after the prime | 43 / 39 | $t(186.9) = 2.91$ | 0.00409 | 0.0123 (3) |
| High-bout − low-bout, change from before to after the prime | 43 / 107 | $t(185.8) = 2.07$ | 0.04 | 0.08 (3) |
| **Fig. 4C. Extinction, active lever: Profile × Session (six daily sessions). 189 rats (40 short-duration, 106 low-bout, 43 high-bout), 1,133 observations** | | | | |
| Profile | 189 | $F(2, 185.9) = 77.32$ | $< 0.0001$ | – |
| Session | 189 | $F(5, 929.0) = 7.16$ | $< 0.0001$ | – |
| Profile × Session | 189 | $F(10, 929.0) = 1.09$ | 0.368 | – |
| Low-bout − short-duration | 106 / 40 | $t(185.9) = 11.50$ | $< 0.0001$ | $< 0.0001$ (3) |
| High-bout − short-duration | 43 / 40 | $t(185.9) = 10.79$ | $< 0.0001$ | $< 0.0001$ (3) |
| High-bout − low-bout | 43 / 106 | $t(185.9) = 1.31$ | 0.191 | 0.191 (3) |
| Session 6 − session 1, short-duration | 40 | $t(929.0) = -0.53$ | 0.595 | 0.595 (3) |
| Session 6 − session 1, low-bout | 106 | $t(929.0) = -4.73$ | $< 0.0001$ | $< 0.0001$ (3) |
| Session 6 − session 1, high-bout | 43 | $t(929.0) = -3.08$ | 0.00215 | 0.00429 (3) |
| Low-bout − short-duration, change from session 1 to session 6 | 106 / 40 | $t(929.0) = -2.02$ | 0.0433 | 0.13 (3) |
| High-bout − short-duration, change from session 1 to session 6 | 43 / 40 | $t(929.0) = -1.75$ | 0.0798 | 0.16 (3) |
| High-bout − low-bout, change from session 1 to session 6 | 43 / 106 | $t(929.0) = -0.05$ | 0.957 | 0.957 (3) |
| Low-bout − short-duration at each of the 6 sessions | 105–106 / 40 | $t = 6.61$ to $8.92$ (df 697.9 to 699.3) | all $< 0.0001$ | all $< 0.0001$ (18) |
| High-bout − short-duration at each of the 6 sessions | 43 / 40 | $t = 6.04$ to $8.05$ (df 697.9) | all $< 0.0001$ | all $< 0.0001$ (18) |
| High-bout − low-bout at each of the 6 sessions | 43 / 105–106 | $t = 0.31$ to $1.76$ (df 697.9 to 699.4) | all $\geq 0.08$ | all $\geq 0.47$ (18) |

### Supplementary Table S2 (continued).

| A. Behavioral mixed-effects models (Figs. 1 and 4B–D) | Rats (n) | Test statistic | p | Holm p (family size) |
| --- | --- | --- | --- | --- |
| **Fig. 4D. Cue-induced reinstatement, active lever: Profile × Condition (extinction session 6 and cue test). 189 rats (40 short-duration, 106 low-bout, 43 high-bout), 375 observations** | | | | |
| Profile | 189 | $F(2, 181.1) = 52.11$ | $< 0.0001$ | – |
| Condition | 189 | $F(1, 180.2) = 41.33$ | $< 0.0001$ | – |
| Profile × Condition | 189 | $F(2, 180.2) = 4.64$ | 0.0108 | – |
| Cue test − extinction session 6, short-duration (2.9 → 4.4) | 39 | $t(181.2) = 0.95$ | 0.346 | 0.346 (3) |
| Cue test − extinction session 6, low-bout (10.0 → 24.8) | 104 | $t(180.6) = 7.08$ | $< 0.0001$ | $< 0.0001$ (3) |
| Cue test − extinction session 6, high-bout (11.6 → 25.7) | 43 | $t(179.0) = 4.64$ | $< 0.0001$ | $< 0.0001$ (3) |
| Low-bout − short-duration, extinction session 6 | 106 / 40 | $t(339.6) = 5.98$ | $< 0.0001$ | $< 0.0001$ (6) |
| High-bout − short-duration, extinction session 6 | 43 / 40 | $t(339.6) = 5.47$ | $< 0.0001$ | $< 0.0001$ (6) |
| High-bout − low-bout, extinction session 6 | 43 / 106 | $t(339.6) = 0.51$ | 0.612 | 1 (6) |
| Low-bout − short-duration, cue test | 104 / 39 | $t(341.9) = 9.36$ | $< 0.0001$ | $< 0.0001$ (6) |
| High-bout − short-duration, cue test | 43 / 39 | $t(340.9) = 8.44$ | $< 0.0001$ | $< 0.0001$ (6) |
| High-bout − low-bout, cue test | 43 / 104 | $t(340.1) = 0.61$ | 0.542 | 1 (6) |
| Low-bout − short-duration, change from extinction session 6 to the cue test | 104 / 39 | $t(181.0) = 2.90$ | 0.00424 | 0.0127 (3) |
| High-bout − short-duration, change from extinction session 6 to the cue test | 43 / 39 | $t(180.2) = 2.53$ | 0.0124 | 0.0247 (3) |
| High-bout − low-bout, change from extinction session 6 to the cue test | 43 / 104 | $t(179.5) = 0.09$ | 0.93 | 0.93 (3) |

Statistical notes (A): F tests are type III tests with Satterthwaite degrees of freedom; t tests compare estimated marginal means on the model scale. Holm correction was applied within each comparison family (size in parentheses). Sample sizes refer to rats in the model or rats contributing to the comparison; group sizes are given in the order of the contrast. Means in parentheses are untransformed counts for paired observations. Repeated comparisons summarized in one row give ranges of statistics. Superscript a denotes the comparisons marked in Fig. 1. All eight selected models converged without singular fits; alternative optimizers produced equivalent estimates. Adding cohort as a fixed effect did not change any inference. Log-transformed models met the specified diagnostic criteria (absolute residual skewness $\leq 1$, excess kurtosis $\leq 3$, residual SD ratio 0.5–2, cell SD ratio $\leq 2$). The square-root model for Fig. 1B exceeded the kurtosis criterion (3.39), but was retained because the negative binomial model had poorer calibration (84 zero-infusion sessions observed, 11 expected; simulation-based residual KS distance 0.051 vs. 0.094).

Sensitivity to model scale: negative binomial mixed models (log link; same fixed effects and comparison families, random effects selected by AIC) agreed with 165 of 175 tests and comparisons. The following differed (selected-model p vs. negative-binomial p; post hoc p values Holm-corrected): Fig. 1C, inactive lever session 5 vs. 1 (0.16 vs. 0.04) and session 9 vs. 1 (0.07 vs. 0.008); Fig. 1E, lever × condition ($p < 0.0001$ vs. 0.256); Fig. 4B, profile × condition (0.0145 vs. 0.129) and high-bout vs. short-duration change (0.01 vs. 0.58); Fig. 4C, high-bout vs. low-bout averaged across sessions (0.191 vs. 0.027) and at session 5 (0.47 vs. 0.03); Fig. 4D, profile × condition (0.0108 vs. 0.103), low-bout vs. short-duration change (0.01 vs. 0.10), and high-bout vs. short-duration change (0.02 vs. 0.25). The selected-model interactions concern changes in transformed counts, whereas the negative binomial interactions concern proportional changes in expected counts. Compared with the original analyses, the high-bout vs. low-bout post-prime level and change comparisons were no longer significant after Holm correction in the selected models (original Mann–Whitney $p = 0.0308$ and 0.02, respectively), and the original rank-score model with continuous session yielded a significant profile × session interaction during extinction ($p = 0.0143$), unlike the adopted categorical-session model. The original analyses are retained in the statistical archive.

### Supplementary Table S2 (continued).

| **B. Models of the four outcomes** | | | | |
|---|---|---|---|---|
| | **Progressive ratio** | **Heroin-primed reinstatement** | **Extinction** | **Cue-induced reinstatement** |
| Rats (n) | 191 | 190 | 188 | 186 |
| Variance explained by sex and cohort ($R^2$, %) | 3.0 | 2.1 | 8.8 | 7.7 |
| Baseline model: sex, cohort and total intake ($R^2$, %) | 50.7 | 29.7 | 43.2 | 32.6 |
| Added by duration and bout percentage (percentage points) | +3.6 | +1.2 | +6.8 | +11.7 |
| $F$ test; Holm-corrected $p$ | $F(2,182) = 7.18$; $p = 0.002$ | $F(2,181) = 1.60$; $p = 0.206$ | $F(2,179) = 12.16$; $p < 0.0001$ | $F(2,177) = 18.54$; $p < 0.0001$ |
| Held-out cohorts, linear model of total intake: points added [95% CI] | +2.9 [−2.3, 7.7]; $p = 0.433$ | −0.4 [−5.9, 4.0]; $p = 0.58$ | +5.7 [−1.2, 12.2]; $p = 0.14$ | +11.1 [2.0, 19.8]; $p = 0.017$ |
| Held-out cohorts, nonlinear model of total intake: points added [95% CI] | +1.5 [−3.8, 5.7]; $p = 0.792$ | −1.9 [−7.6, 1.1]; $p = 0.146$ | −0.1 [−5.5, 4.4]; $p = 0.802$ | +4.8 [−2.2, 10.7]; $p = 0.238$ |
| Joint model, $\beta$ of total intake [95% CI] | 0.30 [0.06, 0.55] | 0.44 [0.15, 0.72] | 0.33 [0.08, 0.58] | 0.42 [0.16, 0.68] |
| Joint model, $\beta$ of duration [95% CI]; Holm-corrected $p$ | 0.36 [0.17, 0.55]; $p = 0.00146$ | 0.15 [−0.07, 0.37]; $p = 0.520$ | 0.39 [0.20, 0.58]; $p = 0.000642$ | 0.34 [0.14, 0.53]; $p = 0.00539$ |
| Joint model, $\beta$ of bout percentage [95% CI]; Holm-corrected $p$ | 0.25 [0.04, 0.47]; $p = 0.101$ | −0.02 [−0.27, 0.22]; $p = 1.000$ | −0.01 [−0.23, 0.20]; $p = 1.000$ | −0.27 [−0.49, −0.04]; $p = 0.101$ |
| High-bout minus low-bout rats, Hedges' $g$ [95% CI] | 1.00 [0.60, 1.44] | 0.55 [0.15, 0.94] | 0.39 [0.04, 0.78] | 0.04 [−0.32, 0.43] |
| **C. Formal comparisons between outcomes** | | | | |
| | **Estimate [95% CI]** | **p** | **Holm-corrected p** | **Rats** |
| $\beta$ of bout percentage: cue-induced reinstatement minus progressive ratio | −0.52 [−0.79, −0.18] | 0.0024 | 0.0096 | 185 |
| $\beta$ of bout percentage: cue-induced minus heroin-primed reinstatement | −0.25 [−0.56, 0.11] | 0.180 | 0.539 | 185 |
| $\beta$ of duration: cue-induced reinstatement minus progressive ratio | −0.06 [−0.28, 0.21] | 0.803 | 0.803 | 185 |
| $\beta$ of duration: cue-induced minus heroin-primed reinstatement | 0.17 [−0.09, 0.43] | 0.184 | 0.539 | 185 |
| Hedges' $g$ (high-bout minus low-bout): cue-induced reinstatement minus progressive ratio, profiles from sessions 10–15 | −0.89 [−1.43, −0.38] | 0.0008 | | 43 high-bout, 103 low-bout |
| the same with the profiles from sessions 10–12 for both outcomes | −0.89 [−1.42, −0.36] | 0.002 | | 38 high-bout, 110 low-bout |

Statistical notes (B, C): Ordinary least-squares regression of rank-based inverse normal scores computed within sex, with sex and cohort included as factors. Intake measures were calculated from sessions 10–12 for progressive-ratio responding and sessions 10–15 for the remaining outcomes. $R^2$ indicates the proportion of variance explained by the entire model. The joint model included total heroin intake, heroin-taking duration, and bout percentage; $\beta$ indicates the standardized regression coefficient. Holm's correction was applied separately to the four primary F tests, the eight regression coefficients for the temporal measures, and the four comparisons between coefficients. Cross-validation results represent additional variance explained in held-out cohorts, relative to the sex-and-cohort reference model, with bootstrap 95% confidence intervals and uncorrected bootstrap p values. Regression confidence intervals are unadjusted. Differences between behavioral profiles are expressed as Hedges' g, with bootstrap 95% confidence intervals; bootstrap p values for effect-size contrasts are uncorrected. Comparisons between regression coefficients and standardized effect sizes across outcomes were conducted in rats with complete data for all four behavioral assessments.

### Supplementary Table S3. Sensitivity analyses and validation.

| **A. Variance added by duration and bout percentage (percentage points; $p$)** | **Progressive ratio** | **Heroin-primed reinstatement** | **Extinction** | **Cue-induced reinstatement** |
| --- | --- | --- | --- | --- |
| Primary analysis | +3.6; $p = 0.0010$ | +1.2; $p = 0.21$ | +6.8; $p < 0.0001$ | +11.7; $p < 0.0001$ |
| Alternative definitions of duration and of a rapid bout (11 definitions): range | +0.9 to +4.0 | +0.5 to +2.5 | +2.8 to +8.1 | +8.9 to +11.8 |
| Nonlinear model of total intake | +2.3; $p = 0.01$ | +0.1; $p = 0.87$ | +1.2; $p = 0.11$ | +5.5; $p = 0.0002$ |
| Raw counts, negative binomial model: likelihood-ratio $p$ | $\chi^2(2) = 9.10$; $p = 0.0106$ | $\chi^2(2) = 0.15$; $p = 0.930$ | $\chi^2(2) = 14.77$; $p = 0.000619$ | $\chi^2(2) = 27.74$; $p < 0.0001$ |
| Adjusted for responding before the test | — | +0.04; $p = 0.942$ | — | +8.1; $p < 0.0001$ |
| **B. Consistency across cohorts** | | | | |
| Held-out cohorts, linear model of total intake: cohorts with a gain | 3 of 5 | 3 of 5 | 5 of 5 | 5 of 5 |
| Held-out cohorts, nonlinear model of total intake: cohorts with a gain | 3 of 5 | 0 of 5 | 2 of 5 | 5 of 5 |
| Within cohorts, $\beta$ of duration: random-effects summary [95% CI]; $I^2$ | 0.34 [0.16, 0.52]; 0% | 0.15 [−0.07, 0.37]; 2% | 0.36 [0.17, 0.55]; 0% | 0.37 [0.17, 0.57]; 0% |
| Within cohorts, $\beta$ of bout percentage: random-effects summary [95% CI]; $I^2$ | 0.19 [−0.03, 0.41]; 0% | 0.05 [−0.22, 0.32]; 25% | −0.04 [−0.28, 0.20]; 29% | −0.20 [−0.50, 0.11]; 45% |
| **C. Cue-induced reinstatement: coefficients of the joint model** | | | | |
| | **$\beta$ of duration [95% CI]** | **$\beta$ of bout percentage [95% CI]** | **$\beta$ of bout percentage, cue-induced reinstatement minus progressive ratio [95% CI]** | **Rats** |
| Primary analysis | 0.34 [0.14, 0.53] | −0.27 [−0.49, −0.04] | −0.52 [−0.79, −0.18] | 186 (185 for the difference) |
| Alternative definitions (11): range of the estimates | 0.12 to 0.45 | −0.42 to −0.03 | −0.51 to −0.22; interval excludes zero in 8 of 11 | 186 (185 for the difference) |
| Nonlinear model of total intake | 0.26 [0.04, 0.48] | −0.225 [−0.454, 0.003] | — | 186 |
| Raw counts, negative binomial model: rate ratio per SD [95% CI] | 1.25 [0.99, 1.60] | 0.73 [0.63, 0.85] | — | 186 |
| Adjusted for responding in extinction session 6 | 0.26 [0.07, 0.45] | −0.26 [−0.47, −0.04] | — | 186 |

Statistical notes: (A) Additional variance ($\Delta R^2$) explained by heroin-taking duration and bout percentage beyond total heroin intake, sex, and cohort under alternative model specifications. All p values in this table are uncorrected for multiple comparisons; Holm-corrected p values for the primary analyses are reported in Supplementary Table S2. Alternative definitions of the temporal measures are described in the Supplementary Methods. Nonlinear associations with total heroin intake were modeled using natural cubic splines. Baseline-adjusted reinstatement models included active lever responding during the 2 h preceding the heroin prime or during the last extinction session. (B) Consistency across cohorts was assessed using leave-one-cohort-out cross-validation and random-effects models of cohort-specific regression coefficients. (C) Regression coefficients are presented with 95% confidence intervals. Differences between coefficients were assessed by bootstrapping rats with complete data for all four behavioral outcomes (185 rats).

### Supplementary Table S4. Validation of the reconstructed infusion times.

| **A. Sessions and infusion times concerned** | **Value** | **Out of** | **Main analysis** |
| --- | --- | --- | --- |
| Sessions with more than 100 infusions | 703 | 2,867 (114 rats) | |
| Infusion times derived from the lever presses, all sessions | 23.1% | 205,694 | |
| Infusion times derived from the lever presses, sessions 10 to 15 | 23.6% | 92,669 | |
| Infusions in rapid bouts that have a derived time, sessions 10 to 15 | 55.7% | 14,924 | |
| **B. Rule of the schedule tested against the stored times** | | | |
| Stored infusion times reproduced by the rule | 99.65% | 158,176 | |
| stored infusions that are in rapid bouts | 97.57% | 16,895 | |
| Sessions in which every stored time is reproduced | 2,565 | 2,783 | |
| High-bout rats with more than 10% of infusions in rapid bouts, stored times only | 34 | 43 | |
| Other rats with more than 10%, stored times only | 0 | 150 | |
| **C. Joint models with the bout percentage computed from the stored times only** | | | |
| Progressive ratio: added by duration and bout percentage (points) | +4.0 | 191 rats | +3.6 |
| Heroin-primed reinstatement: added (points) | +1.2 | 190 rats | +1.2 |
| Extinction: added (points) | +6.8 | 188 rats | +6.8 |
| Cue-induced reinstatement: added (points) | +11.9 | 186 rats | +11.7 |
| Cue-induced reinstatement: $\beta$ of duration [95% CI] | 0.33 [0.14, 0.53] | 186 rats | 0.34 |
| Cue-induced reinstatement: $\beta$ of bout percentage [95% CI] | −0.28 [−0.51, −0.06] | 186 rats | −0.27 |
| $\beta$ of bout percentage, cue-induced reinstatement minus progressive ratio [95% CI] | −0.56 [−0.83, −0.22] | 185 rats | −0.52 |

**Notes:** Infusion timestamps beyond the first 100 infusions of each session were reconstructed from active lever responses occurring more than 20 s after the preceding infusion. (B) Validation of the reconstruction procedure against recorded infusion timestamps. (C) Sensitivity analyses using bout percentage calculated exclusively from recorded infusion timestamps (first 100 infusions per session). “Out of” indicates the total number of sessions, infusion timestamps, or animals used to calculate the corresponding value. “Main analysis” refers to estimates obtained using all infusion timestamps. Confidence intervals for differences between regression coefficients were estimated by bootstrapping at the animal level.
